# Spiders run on large-scale complex terrain with similar speeds but more variable gaits than across flat surfaces

**DOI:** 10.64898/2026.12.08.772233

**Authors:** Jack Vice, Star Mertzman, Leo Feng, Milan Arado, Michael F. Ochs, S. Tonia Hsieh, Suzanne Amador Kane

**Affiliations:** Physics Department, Haverford College, Haverford PA USA; Department of Mathematics and Statistics, The College of New Jersey, Ewing NJ USA; Biology Department, Temple University, Philadelphia, PA USA

**Author notes:** Contributed equally (Jack Vice, Star Mertzman, Leo Feng, Milan Arado).

**Keywords:** terrestrial, uneven terrain, obstacle traversal, gait transitions, path tortuosity, route choice

## Abstract

While many multilegged animals can traverse complex terrains with features large relative to body size, the detailed underlying biomechanics remains understudied. Here we explore how Carolina wolf spiders (*Hogna carolinensis*) locomote on substrates designed to simulate hills and boulder fields in comparison to moving on flat controls. High-speed three-dimensional video of running spiders was analyzed to determine how the kinematics and path tortuosity varied among these substrates. The results showed that the wolf spiders displayed an especially robust response to running on complex terrains, using undiminished, and in some cases even faster, speeds. They followed paths on the hilly terrains with similar geometry to those on flat controls, and showed no preference for minimizing elevation changes. On the boulder fields, they favored lower elevation, more tortuous paths, but they also frequently ran while hugging the edges of the boulders using their legs for guidance and support. Using recent unsupervised learning-based gait clustering with new interpretational approaches, we found that spiders used primarily the expected alternating tetrapod gait on level ground but a wider variety of novel varied gaits on complex terrain. To our knowledge, this work is the first study of the biomechanics of spiders locomoting on solid complex terrain, and the first to analyze locomotion kinematics and gaits in relation to path geometry on complex surface topographies. This study adds to the literature on how animals are able to agilely and flexibly adapt their locomotion to complex terrains, while providing new specifics of the leg motions and trajectories used.

**Summary statement:** Spider ran on simulated hills and boulder fields with undiminished speed but more varied gaits compared to flat ground, and more tortuous paths for the boulder fields only.

## Introduction

Many terrestrial animals have remarkable capabilities for traversing complex terrain rapidly and agilely. For example, desert lizards can run swiftly across sand and rocks (Bergmann et al., 2017; Korff and McHenry, 2011), mountain goats can scale steep rocky cliffs (Lewinson and Stefanyshyn, 2016), and insects can locomote on soil, rocks, and vegetation (Clifton et al., 2023; Nirody, 2023). These terrains often exhibit features at multiple scales, ranging from microscopic textures that influence adhesion and grip, to intermediate scales that complicate limb placement and stability, to larger scales that can necessitate detours or changes in height. This heterogeneity imposes mechanical and sensory challenges that shape locomotor performance and route selection. It also complicates the design of studies of how animals move, use their senses, detect and avoid obstacles, and plan trajectories. Understanding these behaviors also is important for designing robots capable of moving on complex terrain on Earth and beyond (Lewinger et al., 2009; Polzin et al., 2025; Wilde and Murphy, 2019). In spite of this interest, a recent review found few studies of how multilegged animals move over terrain features larger than body size and gradually varying in height (Clifton et al., 2023). In this study, we investigate the biomechanics of spider locomotion in this underexplored regime.

To classify terrain features relevant for locomotion, (Clifton et al., 2023) proposed a dimensionless “roughness ratio”, *κ* = H_terrain_/h_animal_, where H_terrain_ and h_animal_ are, respectively, characteristic vertical sizes of the terrain and animal. However, the terrain’s horizontal scale is often of equal importance: e.g., a deep crevasse with width small compared to animal foot size will not perturb locomotion. To address this, we define a “corrugation ratio”, *χ* = W_terrain_/w_animal_, where W_terrain_ and w_animal_ are horizontal sizes of the terrain and body that influence locomotion. For example, for animals walking across level ground strewn with boulders, W_terrain_ might be the spacing between boulders and w_animal_ the stride length. In this paper, we will refer to values of *κ* and *χ* for other studies either based on Table S1 in (Clifton et al., 2023) or estimated from data in the studies cited.

With this background, we define the large-scale terrain regime of interest in this study as having continuously varying features both high enough and spaced far enough apart that the animal cannot step over or across them (i.e., *κ* >> 1 and *χ* >> 1). Natural examples include hills, boulders, dunes, and valleys, but not features with sheer vertical walls (e.g., columns, cliffs, or stepped terraces). As reviewed in (Clifton et al., 2023), research in this regime has focused on biologging studies of large-scale movement patterns (for large animals) and path choice, navigation in relation to sensory cues, and goal-oriented behaviors such as ball-rolling by dung beetles (Bijma et al., 2024) (for smaller animals), rather than locomotion biomechanics.

Spiders (order Aranea, class Arachnida) present an especially promising system for studying locomotion on complex terrain, given their ability to traverse sand, soil, rocks, leaf litter, live vegetation, webs, and water (Foelix, 2025). To date, terrestrial locomotion by spiders has been studied primarily on uniform, level surfaces, apart from several studies on inclined surfaces with different frictional properties (Gerald et al., 2017; Hao et al., 2019; Prenter et al., 2012; Silva-Pereyra et al., 2019). To our knowledge, spider locomotion on complex terrain has only been studied for spiders running on open wire meshes (Spagna et al., 2007) and for dune spiders that cartwheel across sand (Jäger, 2014). This is especially surprising given the widespread interest in spiders as inspiration for robotics (Cornejo et al., 2024).

To address these knowledge gaps, we studied Carolina wolf spiders (*Hogna carolinensis*, family Lycosidae), a species of large terrestrial spiders that inhabits a diverse range of environments across North America (Punzo, 2003; Rovner, 1989; Shook, 1978). This spider is a cursorial hunter capable of fleeing predators at high speeds (Nelson and Formanowicz, 2005). Wolf spiders were filmed using high-speed 3D video to determine how they traverse three types of artificial substrates similar to complex terrains in their native desert habitats (Fig. 1A): 1. a Flat control substrate; 2. two Hills substrates with gradually varying elevations; 3. a Boulders substrate consisting of a lattice of hemispheres on a flat surface designed to simulate a field of boulder-like obstacles. The Hills and Boulders substrates had features large relative to spider body size. We characterized locomotor performance and quantified path geometry to determine how the spiders’ motion across these large-scale complex terrains related to surface topography. We also performed a detailed gait analysis using recently-developed methods for clustering leg motions (Kane et al., 2025).

**Figure 1.**
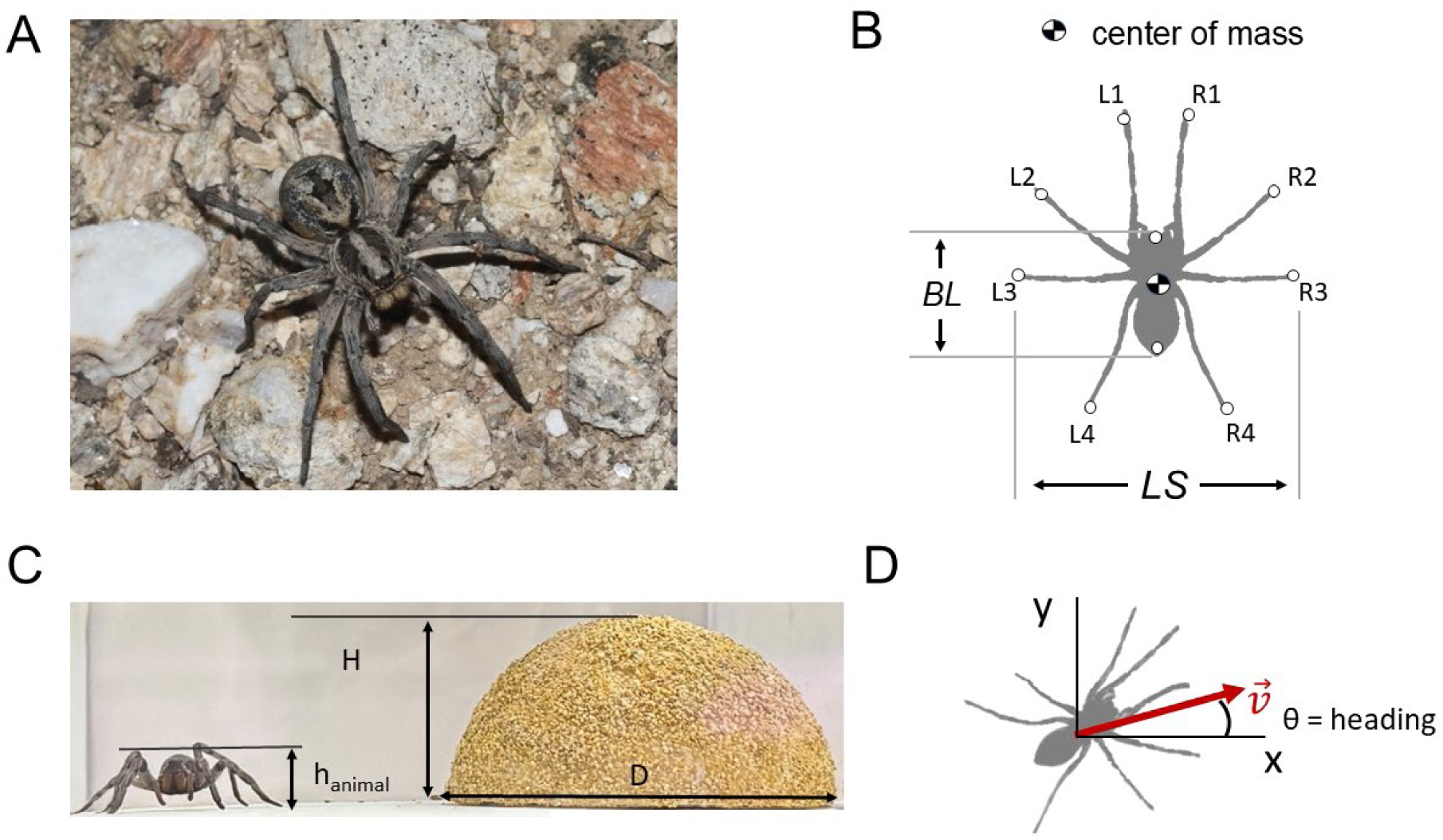
Spider morphology and dimensions in comparison to hemispherical obstacles (artificial boulders). A) Photography of a Giant Carolina wolf spider (Hogna carolinensis) in the Colorado US desert. (James Bailey CC BY-NC 4.0 license, https://www.inaturalist.org/observations/101444270). B) Schematic drawing of a wolf spider showing the location of the body center-of-mass (COM), body length (BL), lateral legspan (LS), leg labels and points tracked for gait analysis (open circles). C) Side view photograph of a wolf spider and artificial boulder (D = 7.50 cm = boulder diameter and H = boulder height; h_animal_ = spider patella height. D) Schematic illustration of the heading angle, *Θ*, between the velocity and x-axis.

To determine how terrain complexity affects spider locomotion and path choice, we tested the following specific hypotheses. For context, for arthropod locomotion on terrain rugged on scales ⪅ body size (0.1 < *κ* ⪅ 1, 0.1 <*χ* ⪅ 1), speed has been found to decrease as roughness increases for spiders and cockroaches running on open meshes (Spagna et al., 2007), for ants, centipedes, and cockroaches locomoting on rugged stepped surfaces (Clifton et al., 2020a; Diaz et al., 2023; Sponberg and Full, 2008; Zeng et al., 2026), and for ants walking on sandpaper and rough natural surfaces (Stark and Yanoviak, 2020; Yanoviak et al., 2017). Reduced speeds also have been found for centipedes negotiating 2D lattices of insurmountable pillar obstacles (*κ* = 6) (Pierce et al., 2026) and for beetles negotiating vertical protruding walls (Hanna and Scharf, 2025).

The Hills and Boulders substrates studied here should present the spiders with similarly uncertain footing and similar requirements for locomotor transitions to accommodate elevation changes and obstacles. We therefore hypothesized that spiders should evince reduced locomotor performance on these complex terrains relative to flat ground, resulting in lower and more variable speeds, and more irregular gaits.

To date, the relationship of route planning to surface topography has been studied primarily for large animal movement ecology. Energy landscape theories developed in this field assume animals choose paths that minimize metabolic energy cost by minimizing changes in gravitational potential energy (Halsey, 2016; Shepard et al., 2013). Although data are mixed for whether small animals are similarly influenced by energy considerations (Birn-Jeffery and Higham, 2014; Halsey and White, 2017), several lines of evidence suggest that arthropods path choice could be guided by changes in elevation: 1. Some arthropods experience an increased metabolic cost of transport for locomotion on more steeply inclined surfaces (Full and Tullis, 1990; Holt and Askew, 2012; Tullis and Andrus, 2011); 2. Ants actively avoid walking on rugged surfaces with features similar to body size (Clifton et al., 2020a); 3. Potential energy landscape models agree with the strenuous motions used by cockroaches to traverse 1D arrays of flexible beams (Wang et al., 2022) and rigid pillars (Han et al., 2021).

Consequently, we hypothesized that spiders moving over hills and boulder fields might choose lower elevation (hence more tortuous) paths compared to those used on level ground to minimize changes in gravitational potential energy (e.g., avoiding boulders and following the flattest route on the Hills substrates and avoiding strenuous locomotor transitions when navigating boulder fields).

We also considered how wolf spiders might use their senses to navigate complex terrain. Wolf spiders have visual acuity (0.2 to 1.6 cycle per deg) comparable to that of house flies and rats (Caves et al., 2018) and a near-panoramic visual field (Clemente et al., 2010); they use vision and vibration sensing to detect and pursue prey (Rovner, 1980; Winsor et al., 2023). Some spiders, including wolf spiders, also hold their forelegs raised like antenna during locomotion (Albert et al., 2001; Blickhan and Barth, 1985; Ward and Humphreys, 1981), suggesting they may use their legs for tactile sensing during locomotion (Barth, 2021).

We therefore hypothesized that wolf spiders should be able to detect and avoid changes in elevation, boulders, walls, and mirror reflections using a combination of vision and tactile sensing to sense landscape features and adjust their movement accordingly.

## Methods

### Data analysis and statistics

All data analysis was performed using MATLAB v2023b with the computer vision, deep learning, statistics, machine learning, curve fitting and signal processing toolboxes (Mathworks, Natick MA, USA); MATLAB functions are denoted by italics. Statistical tests were computed using R v. 3.6.3 (R Core Team, 2025) with a corrected significance level of 0.05. Unless noted otherwise, results are reported as means [95% CI], with ± s.d. reported as a measure of variability. Data and code required to reproduce the results reported here are included as Supplementary Materials or in Dataset 1 (https://doi.org/10.6084/m9.figshare.35107912).

### Animals

We studied a total of N = 10 Carolina wolf spiders, *Hogna carolinensis* (Walckenaer 1805) (Lycosidae, Araneae, Arachnida), a species common throughout North America (ICUN Red List https://www.iucnredlist.org/search?searchType=species, USFWS accessed 8/15/25 https://www.ecfr.gov/current/title-50/chapter-I/subchapter-B/part-17/subpart-B/section-17.11#p-17.11(h)). Captive-bred spiders were purchased as juveniles from a breeder (Jason Booth’s Spiders, Colorado Springs, CO USA), reared in the laboratory, and used in experiments as 23-24 month old adults. Following best practices for spider husbandry (Kralj-Fišer and Gregorič, 2019), spiders were housed individually in ventilated 7 × 11.8 × 5.9 in plastic enclosures with coconut coir substrates with a bark shelter and dried plant matter for enrichment, and maintained on a 12:12 hr light:dark schedule. Temperature and relative humidity were measured using an environmental data logger (model DVTH, Supco, Allenwood, NJ USA). The laboratory conditions for experiments and housing (23.4 ± 0.8 deg C and 65 ± 5 % relative humidity) were similar to those reported for this species’ native desert habitat (Punzo, 2003). Spiders were provided with fresh water ad libitum and fed live cockroach nymphs (*Blaptica dubia*, DubiaRoaches.com, Wichita, KS, USA) at least twice weekly.

Spider body mass (M_spider_ = 1.174 ± 0.328 g) was measured using an analytical balance (accuracy ± 0.5 mg, Explorer model E02140, Ohaus Parsippany, NJ USA). Spider body dimensions (Table S1) were measured in dorsal view in MATLAB from photographs taken on an iPhone XR (Apple Corp, Cupertino CA USA) for body length (BL = 23.4 ± 2.5 mm) defined as the distance from the base of the chelicerae to the caudal end, and the femur-tibia leg joint height (h_animal_ = 0.50 ± 0.05 BL) from the substrate and from video for the lateral legspan during locomotion (LS = 2.34 ± 0.42 BL) (Fig. 1B, C).

### Videography

Videos were recorded by a Chronos 1.4 camera (1280 x1024 pixels, 1000 frame s^-1^, 0.50 ms exposure time, working distance 92 cm; Krontech, Burnaby, BC, Canada) with a 12 mm prime lens (f#/ 2.65, model MP1214-MP2, Computar, Mebane NC USA). The camera was mounted on a rigid frame made of optical rails (Thorlabs, Newton NJ USA) using a custom metal cage (SmallRig, Shenzhen, Guangdong, China), with image plane horizontal to ≤ 0.8 deg (Inclo-Matic model 675 laser level, Checkpoint, Pacoima, CA USA). The camera recorded a top-down main view and two views reflected from two mirrors oriented at 60 deg from horizontal, one of which was also rotated about the vertical. (Fig. 2A) This arrangement allowed 3D tracking of almost all positions on all four substrates, some of which were occluded by surface features on one of the mirrors. Lighting was provided by a flicker-free Godox SL-100W white LED light (model SL-100W, Godox Photo Equipment Co., Shenzhen, Guangdong, China, color temperature 5600 K) with a softbox for even illumination. The arena intensity was 885 lux (model 401025 light meter, Extech, Nashua NH USA), approximating late morning sunlight (Pitts, 1993). Experimenters wore beige gloves to reduce contrast with the substrates.

**Figure 2.**
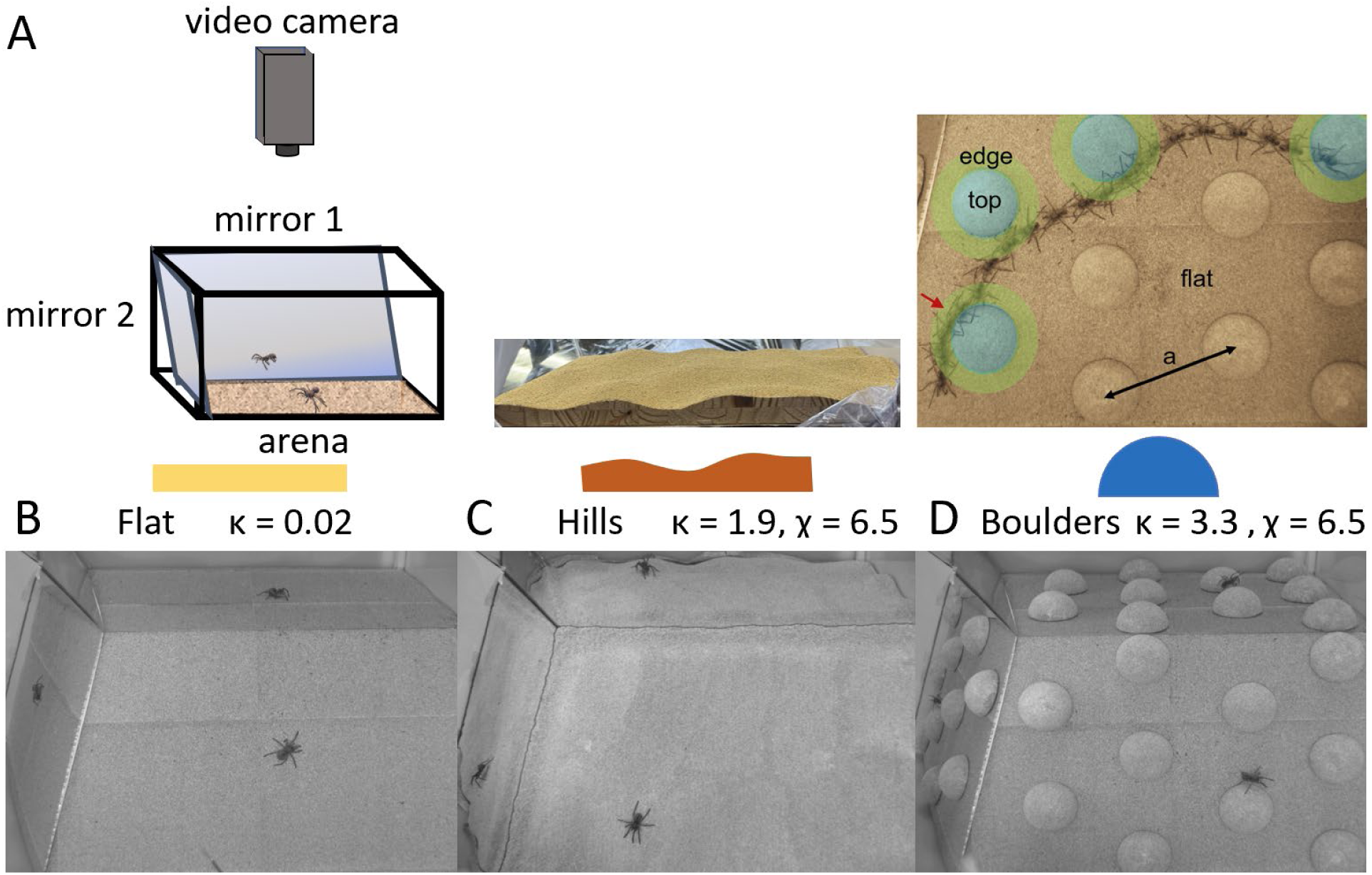
Experimental geometry and substrates. **A)** Schematic image of the camera, arena and two mirrors used for 3D tracking. Still images (top view with specimen), colored icons, roughness ratios, *κ*, and corrugation ratios, *χ* for the B) Flat substrate, C) Hills 1 (inset: substrate side view), and D) Boulders substrate. (inset: lattice constant, a, substrate zones and color codes) (Scalebar: 7.50 cm diameter hemispheres)

### Arena and substrates

The arena in which locomotion experiments were conducted consisted of a frame constructed with 25 mm square extruded aluminum rails, white acrylic walls on 2 sides and mirrors on 2 sides, and a base made from a ½“ thick aluminum breadboard. (Fig. 2A) The arena was mounted on sorbothane pads to reduce vibrations, and the walls and mirrors treated with acrylic polish to prevent climbing. A clear plastic tent-like cover was used to limit air currents. The trapezoidal arena base (38.4 cm wide × 49.4 −57.9 cm long) allowed spiders to move a distance = 16-30 BL = 6-11× their maximum fore-aft legspan across the surface. This combination of substrate area, camera working distance and resolution were selected to enable sufficient resolution for tracking the spider’s body and legs. While the boundaries between both mirrors and the substrate were visible on the main camera video, a 3 cm region along each of the walls was not, limiting the size of the analyzable surface. The diffuse main light source combined with the reflected mirrors and white reflective walls ensured uniform illumination and minimized shadows around substrate features, thereby preventing any region of the arena from serving as a dimly lit shelter.

The four substrates used for locomotion experiments are indicated throughout by the icons shown in Fig. 2B-D. The arena base, which also served as the Flat control substrate, was made of plywood covered with 60 grit (0.250 mm particle size) sandpaper (General Purpose, 3M Corp., St Paul, MN USA) attached using spray adhesive such that the edges between adjacent sheets were flush. (Fig. 2B) The Flat substrate was measured to be flat and level to [+0.7, −0.3] deg along both dimensions using the laser level.

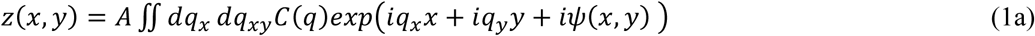

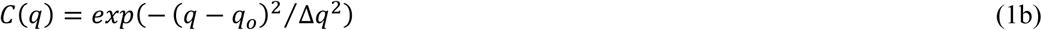

The wave vector used has components (*q_x_*, *q_y_*) and magnitude 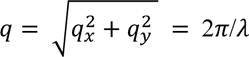, where *λ* = wavelength. The amplitude scale for the rough elevation, z(x,y) is set by A and the Gaussian distribution, C(q). Following (Bijma et al., 2021), we used a mean wavevector q_o_ = 2 *π*/2D and *Δ*q = 0.3 q_o_ to define the range of wavevectors contributing to the surface topography. To randomize the elevation map, the phase, *ψ*(*x*, *y*), was randomly sampled uniformly over [0,2*π*] using *rand* with two different seeds to define the Hills 1 and Hills 2 maps. The range of height variation for both Hills substrates corresponded to a maximum height H_Hills_ = 22.5 mm based on the maximum range of z values for which specimens were visible on at least one mirror in all locations. Both Hills substrates had slopes = 10 ± 5 deg with range [0, 28] deg. The .stl files were used in modeling the relationship of the spiders’ motion relative to each Hills substrate, as well as to fabricate a physical substrate for experiments from pinewood using a CNC routing machine (ShopBot, ShopBot Tools, Durham, NC USA). The resulting 3D machined Hills substrates were polished and coated with sand using the same procedure as for the boulders. (Fig. 2C)

For the Boulders substrate (Fig. 2D), we created boulder-like obstacles using hemispheres (diameter D = 75.0 ± 0.5 mm ≅1.4 LS; height H_Boulder_ = 38.5 ± 0.5 mm) made of closed-cell polystyrene (Michaels, Irving, TX, US). Polyvinyl acetate glue was used to coat the hemispheres (hereafter boulders) with sand sieved to match the particle size of the sandpaper. Ten boulders were arranged on the flat sandpaper-coated substrate in a two-dimensional (2D) hexagonal lattice, following (Pierce et al., 2026). The lattice constant, a = 151 ± 6 mm ≈ 2D, was chosen to match the mean wavelength, *λ*, of the Hills substrates and to ensure enough space between boulder edges (gap = 1.4 LS) to allow spiders to move between neighboring boulders without coming in contact with them. To compare the z-values of the substrates with those for spider paths, we created a 3D model of the Boulder array using Solidworks (Waltham MA US).

The roughness ratios for each substrate correspond to *κ*_sand_ ≅ 0.02 for the Flat surface as well as the sand grains coating the other substrates, *κ*_Hills_ = 1.9 for Hills and *κ*_Boulders_ = 3.3 for Boulders. In addition, we computed the corrugation ratio using the in-plane feature periodicity and spider body length: *χ* = a/BL = 6.5 for the Hills and Boulders substrates.

To relate kinematics and path trajectory data to substrate features, we defined distinct zones on each substrate relevant to locomotion as follows (Fig. 2D inset). Wolf spiders, like many arthropods, have been found to exhibit thigmotaxis (wall-following) behavior in which they favor moving along boundaries (Uiterwaal et al., 2019). The specimens in this study were observed to move along either the arena walls or mirror edges in some trials. We measured a value for the center-of-mass (COM)-boundary distance d_wall_ ≤ W = 0.026 m during this behavior; because spiders often leaned with their legs extending upward along the mirror during this behavior, d_wall_ was less than half the lateral legspan. For all substrates, points on each trajectory were classified as in the “boundary” zone if d_wall_ ≤ W. For the Boulders substrate, we defined a spider as being within a boulder’s “edge” zone if its COM was ≤ ½ LS of the boulder’s edge and > D/2 of the boulder’s center. (Fig. 1B, 2E). Finally, we defined the spider as being in the boulder’s “top” zone if its COM was ≤ D/2 of the boulder’s center. The region of the Boulders substrate that lay within both the boundary zone and one of the boulder zones was classified separately as the “boulder + boundary” zone. Regions on the Boulders substrate were classified as “flat” otherwise.

### Experimental protocol

A locomotion trial was defined as a continuous sequence of running starting from rest and ending when the spider either stopped moving or ran out-of-view on the video. Trials were conducted at least 24 hours after a spider last ate, and at least one week after it molted. We recorded at most one set of running trials on one substrate per day for each specimen. Before each set of trials, the spider was placed on the arena substrate and allowed to rest for several minutes. To initiate a locomotion trial, we started recording videos and used a soft brush to stroke the spider to induce a startle stimulus and encourage it to run (Apontes and Brown, 2005; Fowler-Finn et al., 2013; Nelson and Formanowicz, 2005). Video recording was halted once the spider stopped moving and the video was saved onto a hard drive. During the 2-3 min required for file storage, the spider usually rested or moved a short distance. Because spiders became resistant to running after handling, the next trial began at the spider’s current position rather than a consistent starting point chosen by the experimenter. Successive trials were recorded using the same procedure until the specimen became reluctant to run. At that point, the spider was recaptured and restored to its habitat. In 6 trials, we observed that a spider had secreted silk on the substrate, which was cleaned by brushing before trials were continued.

### Trajectory and kinematics analysis

The spider body COM coordinates were measured through a combination of automated tracking using custom MATLAB code and semiautomated tracking using DLTdv (direct linear transformation digital video) version 8a (Hedrick, 2008) with Deep Learning networks. Each track was checked manually for accuracy. For 3D reconstruction, we calibrated the system using the software package easyWand (Theriault et al., 2014) (wand score 1.26; x,y,z reprojection errors 0.98, 1.16, 1.48 pixels; 1.987 pixels/mm resolution), then used DLTdv to convert the points tracked on the three camera views into 3D coordinates, where x,y,z correspond to the long and short dimension of the arena substrate and vertical, respectively (Fig. 3A). The 3D reconstruction for each substrate was checked by imaging multiple 10 mm diameter beads on each substrate and comparing their reconstructed positions from video with that based on the substrate’s known 3D structure. Each set of tracked x,y,z coordinates was processed using *filloutliers* with linear interpolation and a 75 ms window to replace values more than three median absolute deviations (MAD) from the local median. The coordinates were then processed using *smoothdata* with robust quadratic regression over a sliding 25 ms time window, which is ≤ typical spider sensorimotor reaction times (Weihmann, 2013)). The velocity, **v** = (v_x_,v_y_,v_z_) and heading (direction of the in-plane velocity with respect to x at time t), *Θ* = atan(v_y_/v_x_), were computed using *movingslope* with a quadratic model over the same 25 ms window (https://www.mathworks.com/matlabcentral/fileexchange/16997-movingslope). The mean and s.d. of the speed were computed starting from 25 ms after the spider began moving until 25 ms before it came to a stop to omit intervals of acceleration. Distance traveled along the path in 2D (path length, *S*) was computed using *arclength* (https://www.mathworks.com/matlabcentral/fileexchange/34871-arclength).

**Figure 3.**
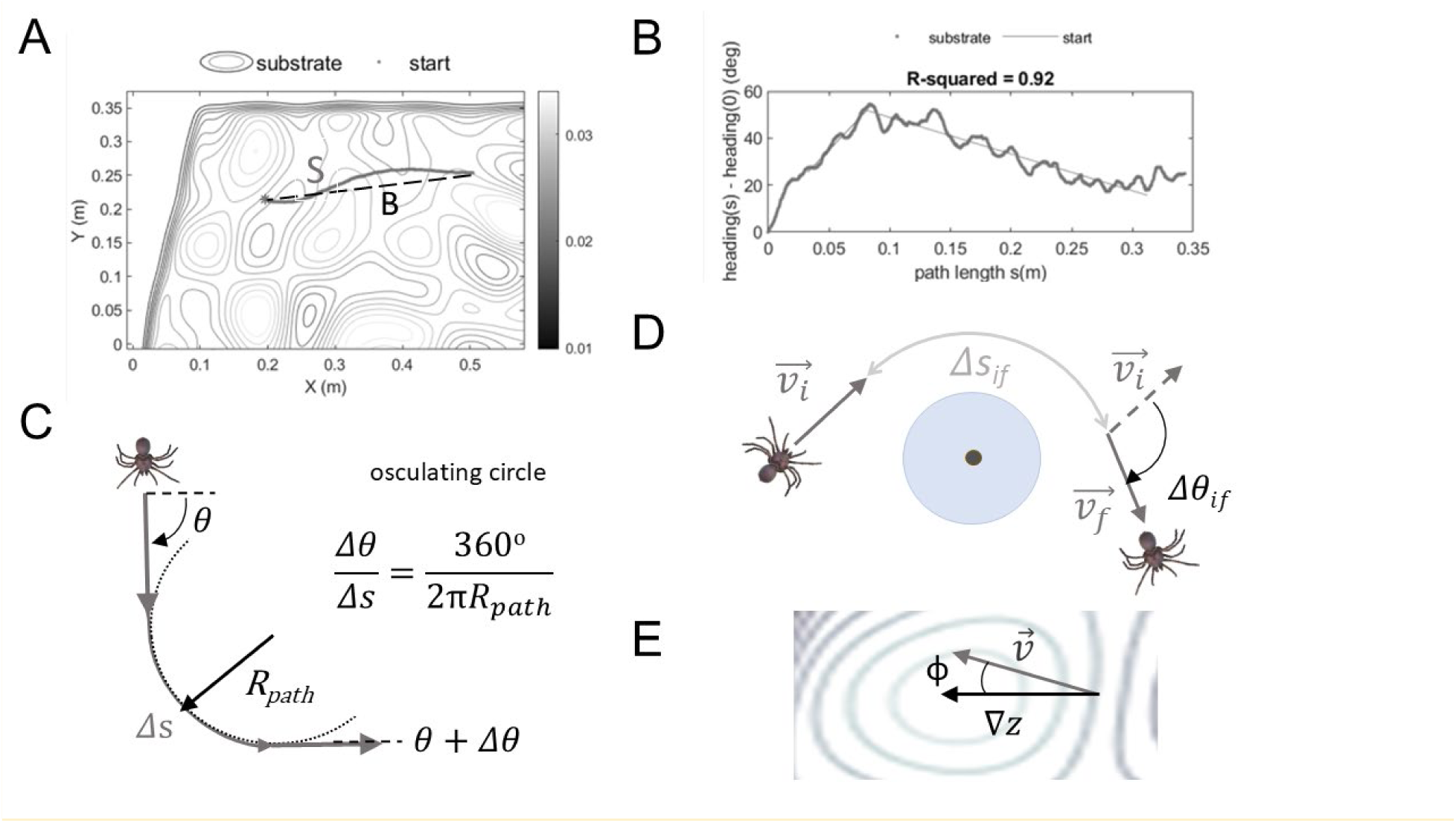
Measures of path geometry in relation to topography. A) Sample spider trajectory during locomotion with length S (solid line) and shortest distance B between the starting point (asterisk) and ending point (dashed line) superimposed on a contour map for the Hills 1 substrate. B) Plot of heading vs path distance (solid line) for an example trajectory on the Hills 1 substrate (dashed line = linear fit with slope *ΔΘ*/*Δ*s). C) Schematic showing how the change in heading due to local curvature relates to an osculating circle with radius R_path_. D) Definition of the pathlength, *Δ*S_if_, and change in heading, *Δθ*_if_, for a close encounter with a boulder. E) Illustration of the angle, *φ*, between the gradient, ∇z = (dz/dx, dz/dy), and velocity, v on a contour map for a Hills substrate.

For the Boulders substrate, we tested whether spiders spent less time in contact with boulders than predicted for a random path (“obstacle avoidance”) by measuring the distribution of their paths in each of the following zones: on top of boulders, near boulders, and on the flat substrate between boulders (see Arena and Substrates above) in comparison to the distribution among these zones for the Boulders substrate as a whole. A chi-squared test treating substrate location as a probability of finding the spider was used with this data to determine if the spider showed a preference for location when traversing the Boulders substrate. The parts of the path close to the boundaries were not considered in this test as the spider was not tracked in all cases when it performed wall-following, invalidating the test in that case.

To quantify the influence of substrate topography on the paths used by the spiders when running on the Boulders and Hills substrates, we measured the distribution of z values for all paths (“path Z”) in comparison with the distribution of z for a uniform distribution of points on the substrate (“substrate Z”). The distributions of z values for all paths on a given substrate (path Z) and the corresponding substrate (substrate Z) were tested for consistency with arising from the same generating distribution using Kolmogorov-Smirnov, Cramer-von Mises, and Anderson-Darling two sample tests. The Anderson-Darling test is more sensitive to the tails of distributions than the Cramer-von Mises test, so that comparing p-values can give an indication of the portions driving statistical significance.

Because maneuvering to avoid boulders or changes in topography on hills might lead to spiders following longer paths, we used several methods to categorize variations in heading during locomotion. First, we used a common measure of tortuosity, the straightness index, SI = B/S, which compares the length of the displacement B (distance from the first to last point) to the contour length, S, of the entire path. (Fig. 3A)

This measure has range [0, 1] where SI = 0 for any closed curve and SI = 1 for a straight line; in general, any value of SI < 1 corresponds to any path with the same ratio of B to S. For comparison, the space between boulders was chosen to allow spiders to follow a straight path (SI = 1) without coming in contact with any boulders. If they instead opted to choose a path that maximized local distance to the boulders on the hexagonal lattice at every point, this would predict SI = cos 30 deg ≅ 0.866.

Second, the location and magnitude of changes in heading vs pathlength were computed to determine when and by how much the spider changed its direction of motion. (Fig. 3B-D) To compute the variation in curvature along the path in relation to feature size, we also plotted the change in heading relative to its initial value vs path length, *Θ*(s) - *Θ*(0) vs *s*. (Fig. 3B) To interpret this plot, we note that paths with a constant rate of turning (i.e., constant slope *ΔΘ*/*Δ*s) can be approximated by an osculating circle with radius R_path_ (Fig. 3C). The local curvature along the path is then given by 1/R_path_ = *ΔΘ*/*Δ*s, where *Θ* is measured in radians. We fit to each 50 mm window of *Θ*(s) - *Θ*(0) vs *s* data using *movingslope* with a local quadratic polynomial, then computed the local curvature along the path from the resulting slopes. Values of 1/R_path_ were compared among substrates and zones on the Boulders substrate. To determine whether spiders veered toward or away from the boulder during a close encounter with pathlength *Δ*S_if_ we also computed the change in heading from the start to end of each encounter, *Δθ*_if_, with a boulder (defined as being in either within the edge or top zones) (Fig. 3D).

Third, for the Hills substrate only, we also measured how the velocity direction related to surface topography by computing the angle, *φ*, between the velocity direction and the local gradient vector (Fig. 3E). Given that *φ* = 0, 90 and 180 deg for running uphill, downhill or at constant substrate height, respectively, analyzing the distribution of *φ*, allowed us to test for preferred patterns of motion relative to surface topography.

### Gaits and limb dynamics

To determine whether spiders adapt their gaits for complex terrain, we tracked the x,y coordinates of eleven keypoints: three body features (the COM, head and caudal end) and the distal ends of all eight tarsi. For each of 10 spiders, we selected one video for each of the Flat, Boulders and Hills 1 substrates that showed the longest path on video that did not include wall-following (30 total videos; the Hills 2 substrate was not considered for gait analysis because of the similarity of all other measures to those for Hills 1, as explained in the Results below.) Before tracking each video, we created a new video centered on the spider’s COM and cropped to show only the region immediately around the spider. This preprocessing step resulted in smaller videos with fewer confounding features to allow faster and more accurate pose estimation (Clifton et al., 2020a). Next, we used a combination of pose estimation using multianimal DeepLabCut (version 3.0.0rc13) (Lauer et al., 2022) and semiautomated tracking using DLTdv as follows. For pose estimation training purposes, all keypoints were manually labeled in 9% of the frames for each video on the Flat and Boulders substrates. We used a ResNet-50-based neural network with 95% training/5% validation fraction, 100 training epochs and other parameters set to the defaults for DeepLabCut to train separate models for these videos. Each network was then used to predict keypoint coordinates on all frames of the videos used for training; the network trained on the Flat substrates also was used to predict keypoints on the Hills 1 substrate. Because the labels predicted by DeepLabCut required extensive manual corrections, semiautomated manual tracking in DLTdv was used to correct each video for missing and mistracked points. Custom MATLAB code then was used to preprocess the data, as described above. The resulting coordinate data were used to compute the oscillatory motion of the tarsi, y_i_(t), along the cranial-caudal axis in a COM centered frame. This data was used to compute the phase of oscillation for each ith tarsus (foot), *φ*_i_, as defined in (Revzen et al., 2013), and the set of all relative oscillation phase differences, *Δφ* = {*Δφ*_1_, *Δφ*_7_} where *Δφ*_i_ =*φ*_i+1_ - *φ*_i_, between each ith pair of adjoining tarsi, where i = 1, 2, 3, …7 correspond to leg labels L1, L2, …, R2, R1 in Fig. 1B. Data samples (i.e., values of *Δφ* for each frame) were labeled by substrate and zone. For gait analysis, we excluded all data samples in which the spider was in the boundary zone. To further characterize leg motions, we computed the stride frequency, f_stride_, based on the mean spacing between maxima of y_i_(t) vs time. We classified the ith tarsus as being in stance (i.e., on the ground and therefore moving posteriorly to the body COM) when y_i_(t) < 0, and used this to compute the duty factor (fraction of the stride period in which the foot is in stance).

The resulting phase difference data for all specimens on all substrates were merged into a single dataset. The latter was used to compute the distribution of gait patterns using the gait space metric described in (Wilshin et al., 2018) with the unsupervised learning methods described in (Kane et al., 2025); the ability of this method to identify clusters corresponding to known gaits correctly was validated using simulated model gait data with random noise. This method entailed first computing the distance in a 7-dimensional hypertoroidal gait space between each pair of phase difference samples *Δφ* using custom MATLAB code, then creating an agglomerative hierarchical cluster tree from these pairwise distances using Ward’s linkage. The resulting dendrogram was inspected to determine the number of clusters with the greatest dissimilarities. Finally, *cluster* was used to sort the phase difference samples into clusters of phase differences with similar phase relationships labeled by substrate and zone. Distances in gait space with range [0, 1] were computed among substrates for use in hypothesis testing.

We used three methods to interpret the leg dynamics corresponding to clusters in gait space. First, we compared the measured gait clusters to hypothesized model gaits. Previous studies of spiders and other eight-legged arachnids have compared their leg movement patterns to the alternating tetrapod trotting gait in which legs move in synchrony within each of two “tetrapods” (sets of four diagonally-opposed alternating legs consisting of {L1, L3, R2, R4} and {L2 L4 R1 R3}), and each tetrapod moves 0.5 cycle out of phase with respect to the other tetrapod (Fig. 1B) (Spagna and Peattie, 2012). This model gait is a form of metachronal wave in which the oscillation cycle of adjacent legs is offset by a fixed phase difference, 0.5 cycle, similar to the alternating tripod gait used by insects. We therefore compared measured gait clusters with this model gait using the distance in gait space between the mean phase differences, *Δφ*, for each cluster and substrate, computed as circular means (Berens, 2009), and the alternating tetrapod, **Δ**_Alt4Pod_.

In addition, we used several new interpretational approaches that did not rely on the model gait. First, plots of the path for each trial were colored by assigned gait cluster at each point to determine whether clusters were used consistently over wide ranges of motion or only for short intervals. Second, the mean phase differences for each gait cluster were used to create gait footfall diagrams, which were then examined for patterns with characteristic phase offsets between ipsilateral and contralateral leg pairs. Third, the circular standard deviation, c.s.d., (Berens, 2009) was computed for each cluster’s phase difference data *Δφ* to measure the variability of phase relationships between leg pairs in each cluster.

## Results

For the kinematics and trajectory analysis, we analyzed a total of n = 495 trials for N = 10 specimens ( ≥ 111 trials/substrate, ≥ 10.7 trials for each combination of specimen and substrate; mean trial duration 970 frames) (Table S1). Movie 1 shows examples of spiders running on each type of substrate.

### Running performance

Comparing mean speeds for each substrate using t-tests, all differences were found to be highly significant (p < 0.00001), as expected for small differences in means with large numbers of observations (Fig. 4A). We therefore also computed effect size as Cohen’s d, the ratio of the difference between the means of the two distributions divided by their pooled s.d. (Cohen, 2016; Sawilowsky, 2009). This analysis indicated very similar speeds (small or very small effect sizes) for all comparisons between substrates except for medium effect sizes for the Boulder top vs the Boulder flat and the edge zones (16% and 19% greater speed, respectively), and on the Hills 2 vs Boulder edge zones (medium effect size, 18% greater speed) (Fig. 4A, Table S2).

**Figure 4.**
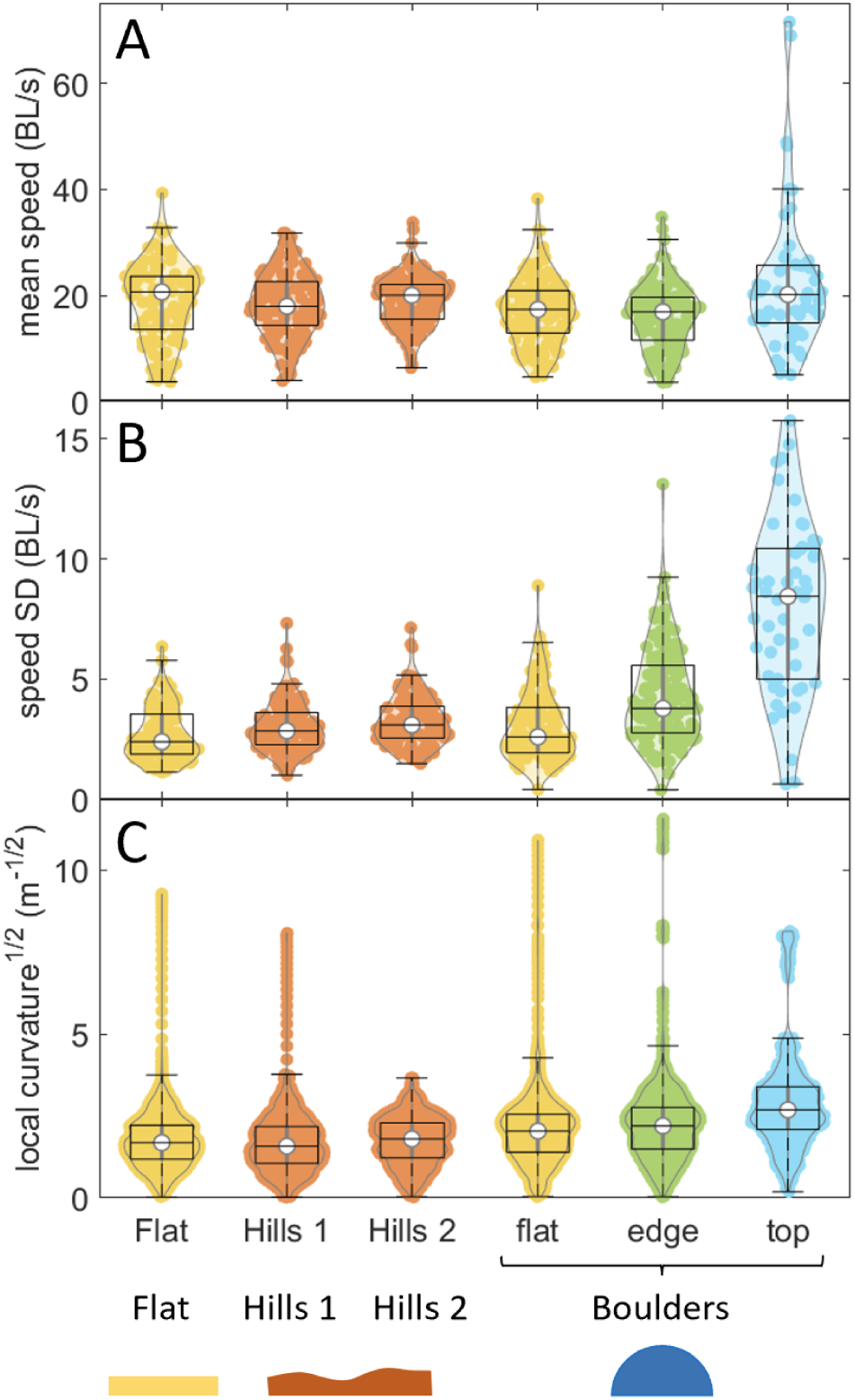
Kinematics and local curvature. Comparison of A) mean speeds and B) speed s.d., and C) the square-root of the local curvature (R_path_^-1/2^) among substrate zones. (Filled colored markers are violin plots. Open circles and central bars indicate medians, boxes [25, 75]% percentiles, and whiskers the range exclusive of outliers.)

To compare the variability in speed among substrates, the s.d. of the speeds during each trial also were analyzed using t-tests and Cohen’s d (Fig. 4B; Table S2). Once again, all differences were highly significant (p < 0.00001). Effect size analysis showed that speeds were much more variable on the Boulder top zones compared to all other substrate regions (very large effect size; 120-250% greater) and on the Boulder edge zones compared to the Flat substrate (large effect size; 58% greater) and the Hills and Boulders flat zone (medium effect size; 33, 22, 46% greater, respectively). Other comparisons gave small or very small effect sizes apart from the Hills 1 and 2 speed s.d. being more variable than Flat surfaces (medium effect size; 19, 29% greater, respectively).

### Trajectory analysis

We used ANCOVA with Tukey’s honest significance difference to determine if the tortuosity of entire paths (excluding wall-following) varied among substrates. While the dependence of SI on pathlength is highly significant (p = 0.00002), the interaction of the slope of SI vs pathlength and substrate is not significant (p > 0.4). We therefore tested for significance on intercept, assuming a common slope using Tukey’s honest significant difference test (Table S3). This indicated that the tortuosity did not differ significantly between paths on the Flat and Hills substrates, but that spider paths were significantly more tortuous on the Boulders than the other substrates. Furthermore, most (82.6%) paths on the Boulders substrates were more tortuous than required to maximize distance to the nearest Boulder.

Fig. 4C shows plots of the square-root of the local curvature (R_path_^-½^) among substrates to visualize differences in this widely varying measure. For local curvature, while all differences between substrates and zones were significant (p < 0.00001), most comparisons resulted in small or very small effect sizes. The exceptions were paths on the Boulder top zone, which had a greater local curvature than those on the Flat and Hill 1 and 2 substrates (large effect size; 154, 189, 123% greater, respectively) and on the Boulder flat zone (medium effect size; 74% greater) (Table S2)

For each of the Hills 1, Hills 2, and Boulders substrates, the distribution of elevations (substrate Z) was significantly different from that of all paths on that substrate (path Z). (All distributional tests (Kolmogorov-Smirnov, Anderson-Darling, Cramer-von Mises), p < 0.0001) (Fig. 5A, B; the Hills 1 and Hills 2 elevations were merged due to their similar distributions.) Spiders running on the Hills substrates evinced a very small effect size preference for higher elevations (Cohen’s d = −0.19), while, by contrast, spiders running on the Boulders substrate displayed a small effect size preference for lower elevations (Cohen’s d = 0.41).

**Figure 5.**
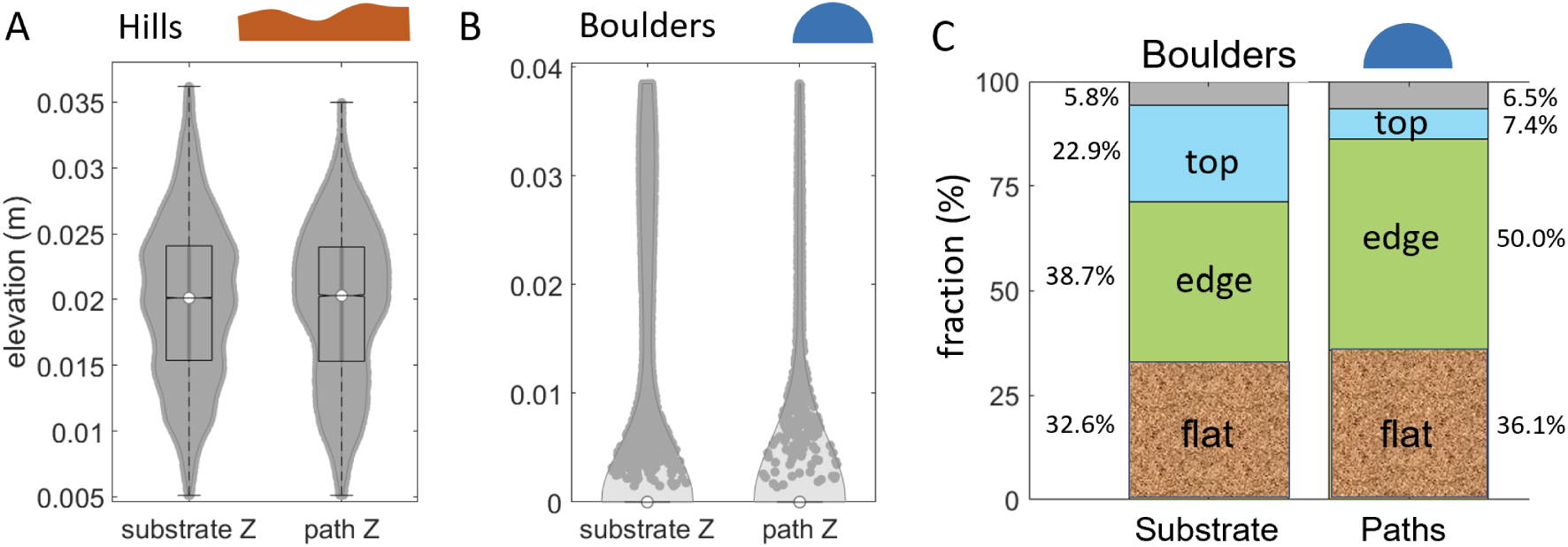
Distributions of path coordinates vs substrate topography. Comparison of elevations for all spider paths on a substrate (path Z) with the distribution of elevations on the substrate itself (substrate Z) for A) both Hills substrates, and B) the Boulders substrate. (Filled colored markers are violin plots. Open circles and central bars indicate medians, boxes [25, 75]% percentiles, and whiskers the range exclusive of outliers.) C) Comparison of the fraction of points on the Boulders substrate (Substrate) in each zone pictured in Fig. 2D inset with the fraction of spider positions on each Boulders substrate zone during locomotion (Paths). (Gray bars indicate fraction of substrate in the boulder + boundary zone.)

Fig. 5C shows the distribution of all paths among zones on the Boulders substrate (excluding wall-following) compared to all points on the Boulders substrate (Fig. 2D inset). The difference between these distributions was highly significant (chi-squared test, p < 0.00001) with residuals indicating that the spider was far more likely to be found at the Boulders edge zone (r = 25) and far less likely on the Boulders top (r = −44) than predicted by chance.

To determine if the spiders showed a preference for running uphill, downhill or on the level, we analyzed the distribution of the angle, *φ*, between the velocity and the local gradient (Fig. 3E) for each Hills substrate. This angle was broadly distributed about a median value, *φ* = 89 and 90 deg for Hills 1 and 2, respectively, corresponding to running on the level (Fig. 6A). Given the large number of measurements, the Kolmogorov-Smirnoff test against a uniform distribution in *φ* was highly significant (Hills 1: n = 15775, Hills 2: n = 14908); however, this test is generally viewed as unreliable for large numbers of samples. To address this, 100 draws of sample size 100 were taken for each distribution, and the resulting p-values were tested against a uniform distribution (the null hypothesis), which gave insignificant results. We conclude that it is likely that the spiders show no preference in *φ* (i.e., no preference for direction relative to the local slope) as suggested by the histograms of *φ* in Fig. 6A.

**Figure 6.**
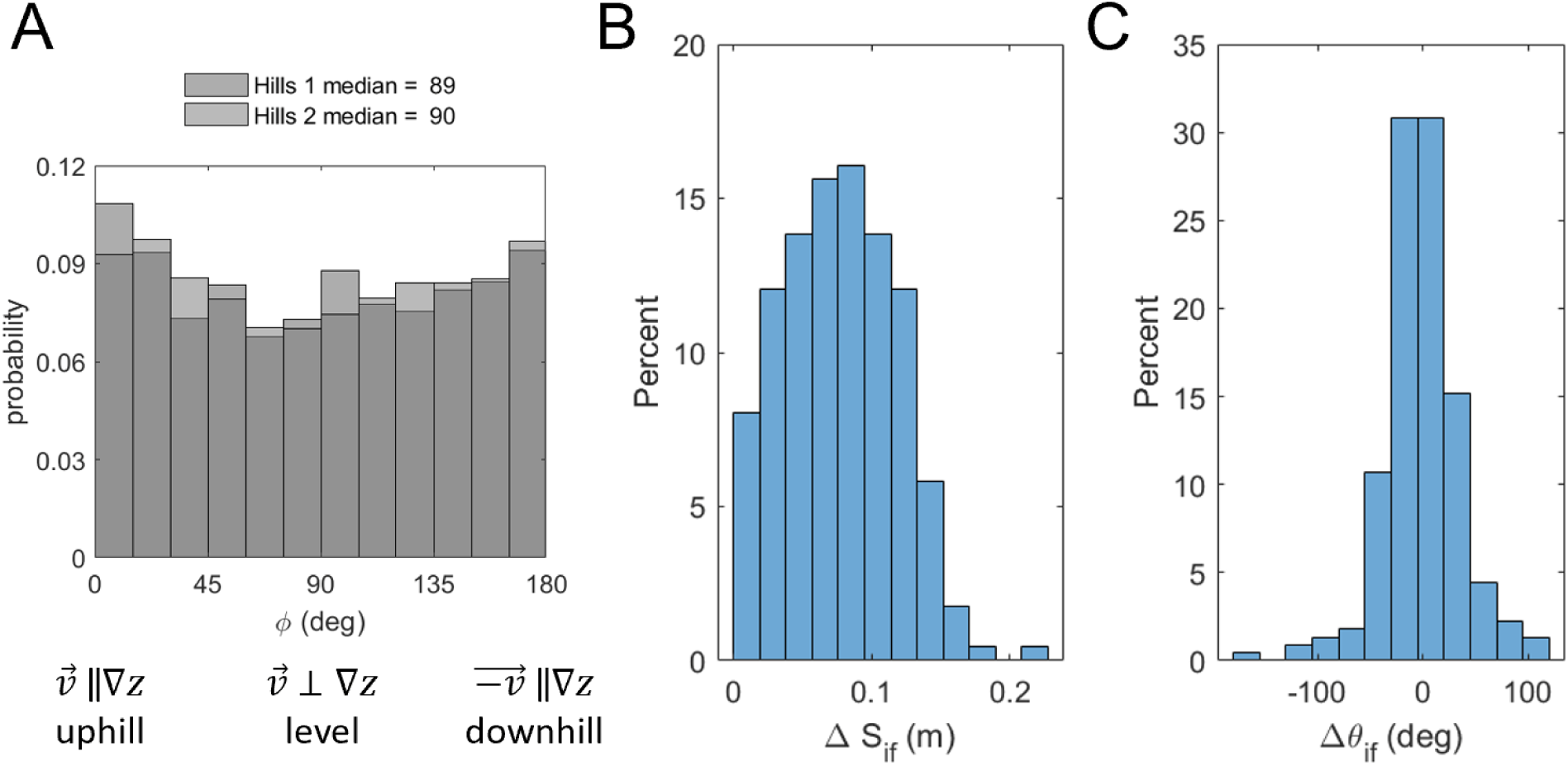
Measures of spider path geometry on Hills and Boulders. A) Histogram of the angle, *φ*, (Fig. 3E) between the velocity and local gradient for the two Hills substrates. Histograms of B) pathlengths and C) change in heading, Δ*θ_if_*, on the Boulders substrate during close encounters (i.e., when the spider passed within a boulder’s edge zone).

For the Boulders substrate, we used the path coordinates to measure distinct closest approaches by a spider to each boulder along its trajectory (“spider-boulder interactions”). In “close encounters”, the spider’s COM passed within the edge or top zones of the boulders. (Sequences in which the spider initially started its run in these zones were not included in the following analysis.) Of a total 306 spider-boulder interactions, 73% (224/306) were close encounters. Spiders ran in the edge zone and on top of a boulder in 79% (177/224) and 21% (47/224) of close encounters, respectively. When spiders entered a boulder’s edge zone, they stopped at its base in 4% (8/224) of close encounters (6% trials) of close encounters, but never reversed direction.

When running near or on top of boulders the spiders traveled a distance ≈38% of the edge zone’s outer circumference (*Δ*S_if_ = 0.077 ± 0.041 m (Fig. 6B). The change in heading from the start to end of each sequence of running near or on the boulder, *Δθ*_if_ = 0.0 ± 36.0 deg, was consistent with zero median (Wilcoxon signed rank test, p = 0.95, n = 224 encounters); i.e., the spider neither tended to veer toward nor away from the boulders during encounters (Fig. 6C).

### Gaits and limb dynamics

Fig. 7A-C show typical gait footfall patterns measured from leg motions used by spiders running on the Flat, Hills 1 and Boulders substrates. (Fig. 7D shows the ideal alternating tetrapod pattern for comparison.) The corresponding mean stride frequency and stride length did not differ significantly among substrates (Fig. 7E, F; Table S3). Fig. 7G shows that, while wolf spiders most frequently had the expected four legs in stance during running, they also had a broad distribution of legs in stance around this value. Furthermore, the spiders tended to keep more tarsi on the ground when running on the Hills 1 and Boulders substrates compared to the Flat surface (chi-squared, p < 0.00001; Table S4). The duty factors for each combination of leg and substrate are shown in Fig. 7H (Table S3). There was no significant difference between substrates for the duty factors for the middle legs (i.e., L2, L3, R2, R3). However, the forelegs (L1, R1) had a higher duty factor on the Boulders compared to the Flat and Hills 1 substrates, with the hindlegs (L4, R4) showing a similar though weaker tendency. Considering comparisons among groups of legs, we found the middle legs had a duty factor significantly higher than that of the hindlegs for all three substrates and the forelegs for only the Flat and Hills 1 substrates (large and medium effect sizes) (Table S5). In summary, this indicates the increase in number of legs in stance over four was primarily due to the middle legs for the Flat and Hills 1 substrates, and to all legs for the Boulders substrate.

**Figure 7.**
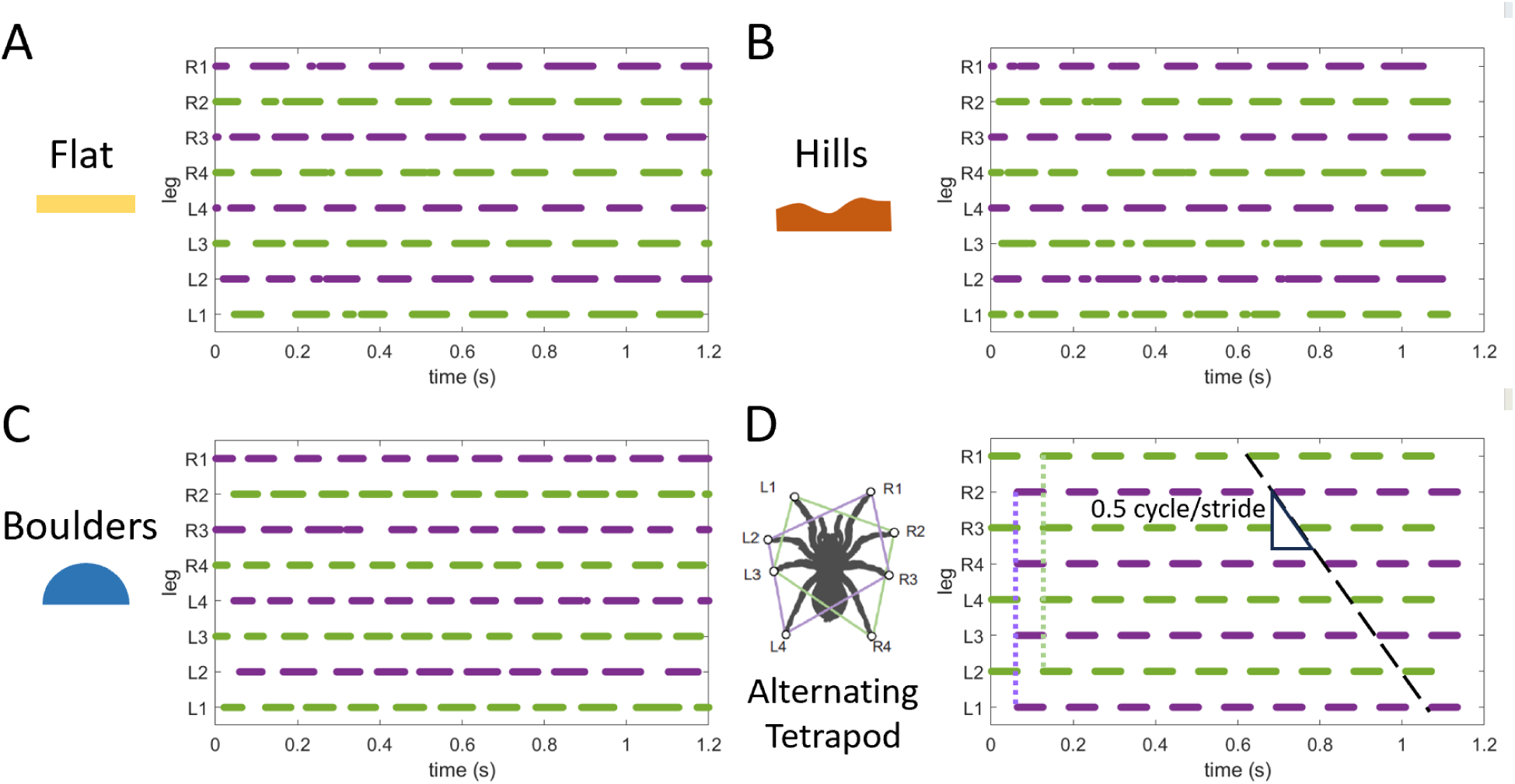
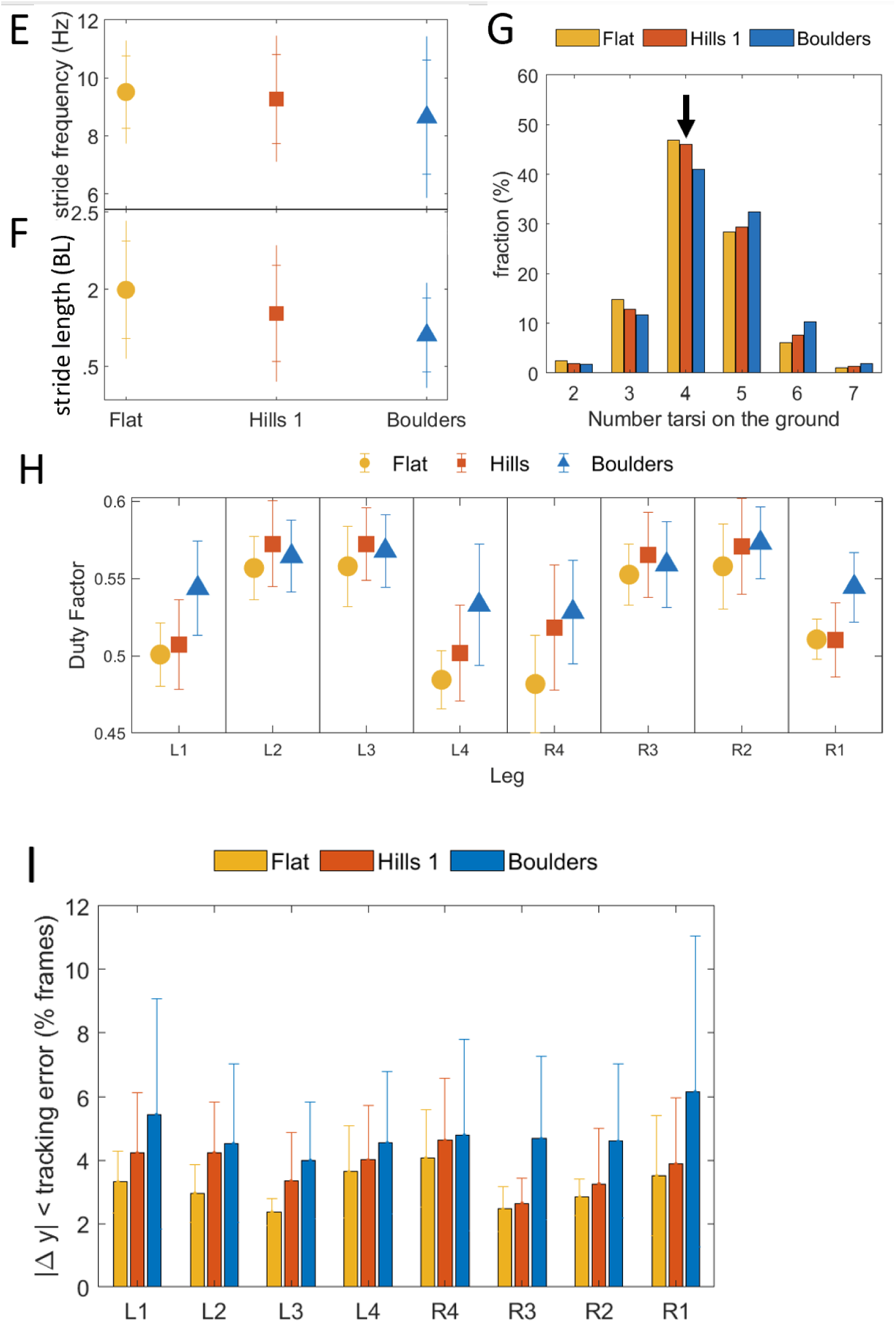
Measured gait parameters. Typical gait footfall diagrams for spider locomotion on the A) Flat, B) Hills 1, and C) Boulders substrates and D) alternating tetrapod. Green and purple solid lines indicate when tarsi in each tetrapod (D inset) are in stance. In D), green and purple vertical dashed lines illustrate synchronous motion of each tetrapod and a diagonal black dashed line connecting all legs indicate adjacent pairs of legs move 0.5 cycle out of phase. Mean values for each substrate of E) stride frequency and F) stride length. G) Distributions of the number of tarsi in stance by substrate (black arrow: 4 (ideal tetrapod)). H) Duty factor for each leg and substrate. I) Fraction of the frames for each substrate in which each leg moved by less than the measurement error. (Error bars with and without caps = 95% CI and s.d. respectively.)

To determine whether different legs spent more time moving at the same rate as the body (i.e., passively gliding or dragging), we computed the fraction of frames in which each leg moved by less than the tracking error (< ±1 mm/frame) relative to the COM. While intervals of near zero motion are expected at the extremes of any oscillatory motion, the fraction of frames at which this occurs should be enhanced for passive motions. Fig 7I shows that for all legs, very slow motions were found more often for locomotion on Boulders than the Flat or Hills 1 substrates (chi-squared, p < 0.00001; Table S4). In addition, the fractions for the hindlegs are higher than other legs for the Flat surface, consistent with their being dragged more often. For the other substrates there was no evidence for a difference in passive motion among legs.

To interpret further the measured gait data, we performed hierarchical clustering on the underlying phase differences, *Δφ* (35,652 total frames; 30 videos; 11.8 ± 3.9 strides/video). The resulting dendrogram (Fig. 8A) shows the dissimilarity, based on distance in gait space, at which each pair of *Δφ* data samples were merged. Data were grouped into four clusters corresponding to the greatest merger heights (i.e., greatest distances between pairs of samples in gait space). This clustering procedure was performed without reference to any ideal gaits, enabling identification of patterns of leg motions independent of existing models. To facilitate comparison with the alternating tetrapod, the four clusters were labeled C1, C2, C3, and C4, in order of least to greatest mean distance, **Δ**_Alt4Pod_, from each cluster to the ideal gait (Fig. 8B).

**Figure 8.**
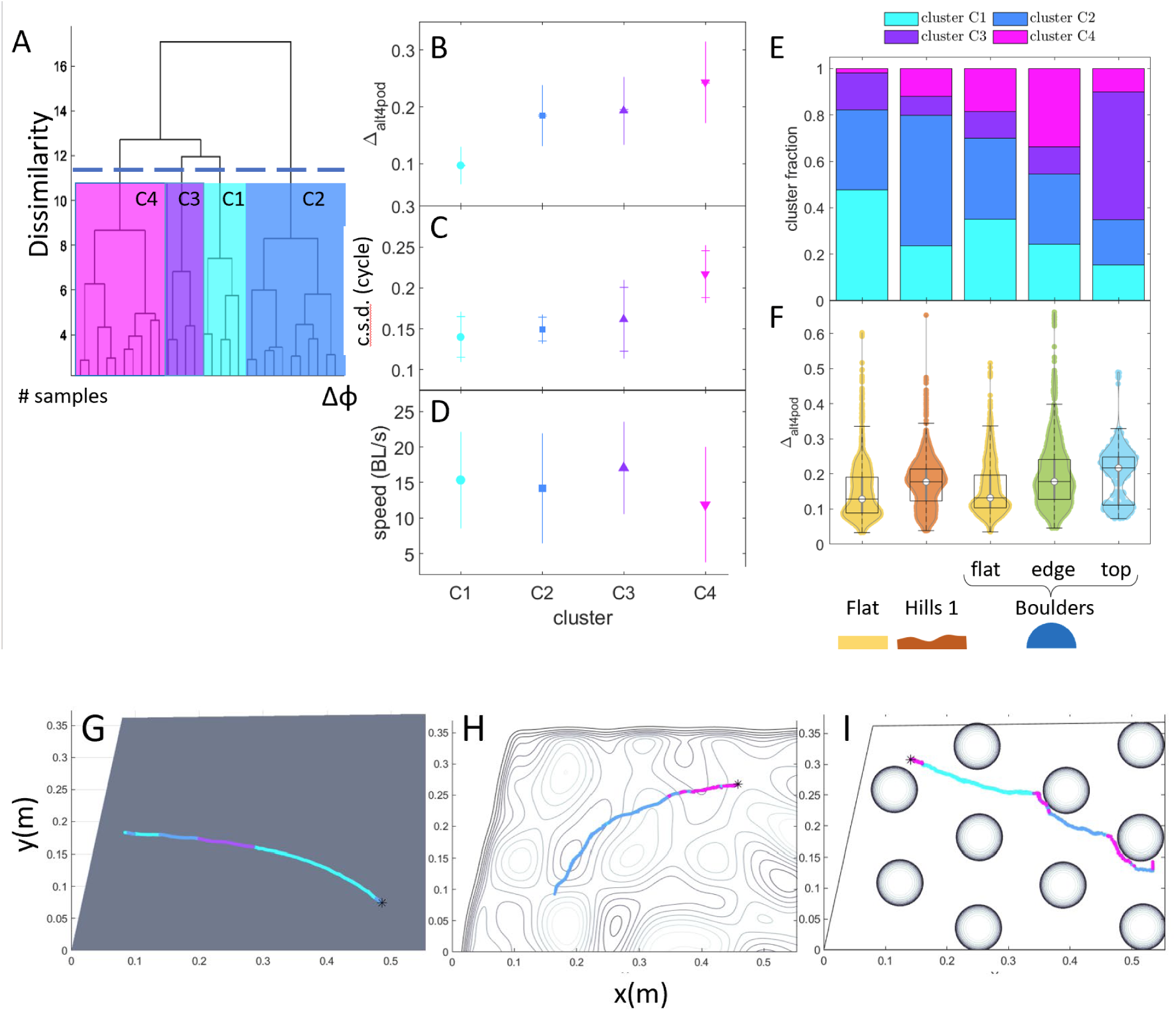
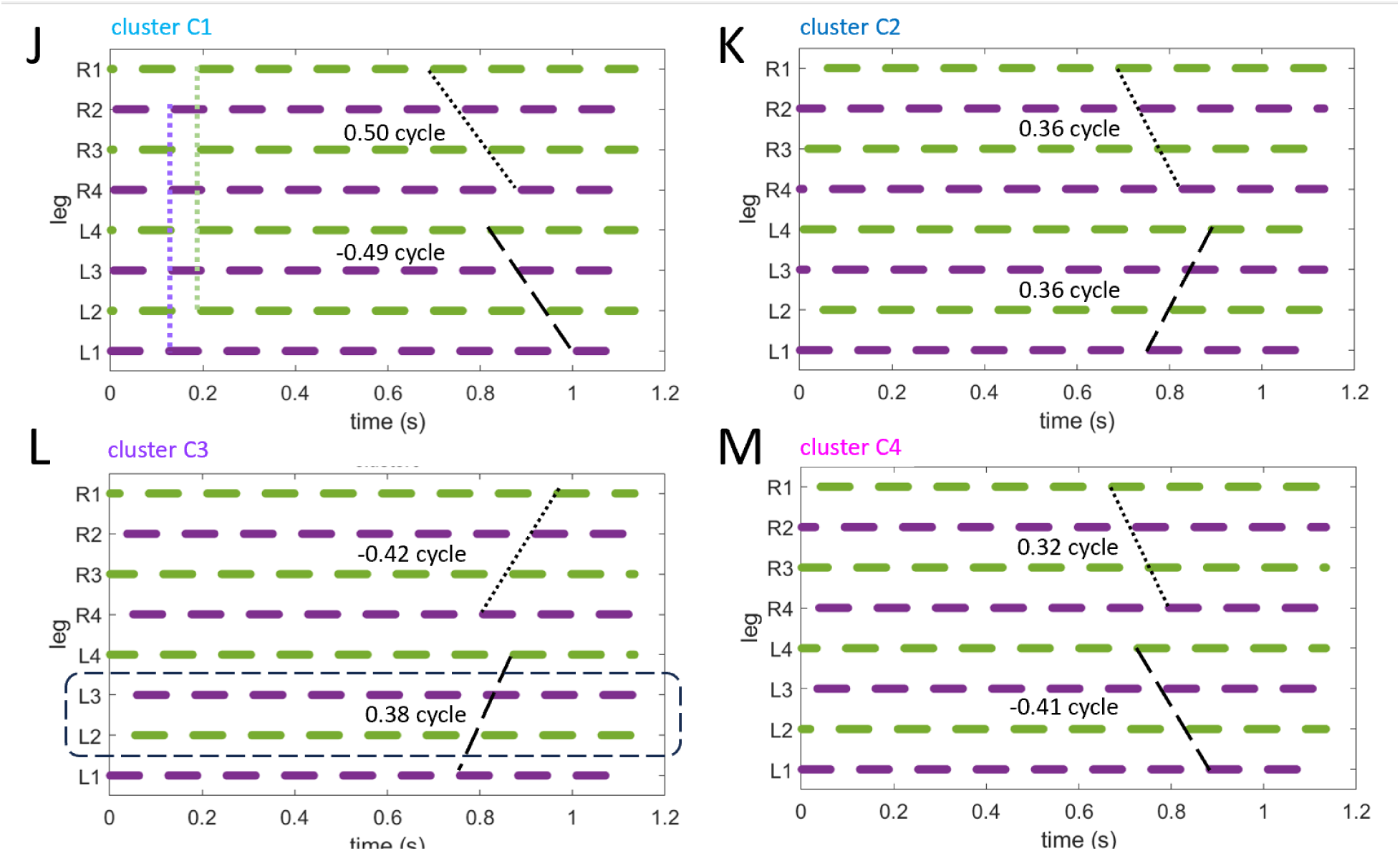
Results of the clustering analysis of spider gaits. A) Dendrogram from hierarchical clustering of the phase difference data for all specimens and all substrates, showing the dissimilarity level at which data were divided into 4 clusters: C1, C2, C3, C4. Values by cluster for B) **Δ**_Alt4Pod_, gait space distance to the alternating tetrapod gait, C) circular standard deviation (c.s.d., variability of phase differences between legs), and D) speed. (Error bars with and without caps = 95% CI and s.d. respectively.) Distribution for each substrate zone of E) phase differences, *Δφ*, among gait space clusters and F) **Δ**_Alt4Pod_ values. Typical plots of paths colored by cluster for G) Flat, H) Hills 1 and I) Boulders substrates. (See Fig. S4 for all plots.) J-M) Gait footfall diagrams based on the mean phase differences between adjacent legs for each cluster. Diagonal lines illustrate the mean phase difference between adjacent legs on the left (dashed) and right (dotted) side of the body.

The distribution of samples in each gait cluster during spider locomotion differed significantly among substrates (Fig. 8E, Table S5). On the Flat and Hills 1 substrates, clusters C1 and C2, which most closely resemble the ideal gait (Fig. 8B) constituted over 80% of samples. On the Boulders substrate, there was substantial variation based on whether the spider was on the flat, edge, or top zones: on the flat zone, the proportion of clusters C1 and C2 was slightly lower than found on the Flat and Hills 1 substrates, while on the Boulder edge cluster C4 was used far more than on other zones and cluster C3 was used more on the tops than for the other cases.

Fig. 8F shows the distribution of distance to the ideal gait **Δ**_Alt4Pod_ among substrates and Fig. 8G-I, S1-S3 shows paths colored by gait clusters. These results are consistent with the gait clusters describing distinct patterns of leg motions over extended durations during locomotion, rather than small random deviations from an ideal gait, which would likely correspond to randomly distributed clusters along each path and monomodal distributions of **Δ**_Alt4Pod_ for each substrate with different means.

To aid further in interpreting the leg motions for each gait cluster, we computed footfall diagrams for each cluster using the mean phase differences between leg pairs (Fig. 8I-L). We also computed the mean phase differences with range [-0.5, 0.5] cycle between: 1. all ipsilateral pairs of adjacent legs, <*Δφ*_i_>_S_, where S = R, L for the right and left sides; angle brackets indicate averaging over all leg pairs on each side of the body (R4-R3, R3-R2, R2-R1 and L4-L3, L3-L2, L2-L1); and 2. contralateral pairs of legs, <*Δφ*>_CL_, (i.e., averaging over the phase differences between L1 and R1, L2 and R2, etc.)

This analysis revealed that each gait cluster in this study can be described by two metachronal waves, one for each side of the body. To interpret these metachronal waves, we note that perfect asynchrony (i.e., the most out-of-phase leg pair motions possible) corresponds to <*Δφ*_i_>_S_ = ± 0.5 cycle. Smaller values of |<*Δφ*_i_>_S_| indicate the legs in each ipsilateral pair are closer to moving in synchrony, with more legs in stance at any given time. The sign of <*Δφ*_i_>_S_ indicates whether the more anterior leg in each adjacent pair leads or lags the phase of the other leg by |<*Δφ*_i_>_S_|. Similar reasoning holds for the contralateral mean phase difference, <*Δφ*>_CL_. For example, the alternating tetrapod gait has ipsilateral phase differences <*Δφ*_i_>_R_ = <*Δφ*_i_>_L_ = 0.5 cycle and contralateral phase difference <*Δφ*>_CL_ = 0.5 cycle.

Given this background, we see that the clusters C1 and C2 most frequently used for locomotion on Flat and Hills 1 substrates correspond to laterally symmetrical metachronal waves (i.e., the mean phase difference between legs pairs on the left are the same as on the right side: <*Δφ*_i_>_R_ ≃ <*Δφ*_i_>_L_).

Specifically, cluster C1 has mean ipsilateral phase differences very close to the values of 0.5 cycle for the alternating tetrapod: <*Δφ*_i_>_L_ = −0.49 ± 0.03 and <*Δφ*_i_>_R_ = 0.50 ± 0.04 cycle (Fig. 8J) and mean contralateral phase difference <*Δφ*>_CL_ = 0.47 ± 0.07 cycle, (Fig. 8D). Cluster C2 has lower mean ipsilateral phase differences, *Δφ*_i_>_L_ = 0.36 ± 0.10, <*Δφ*_i_>_R_ = 0.36± 0.07, indicating that the legs on each side move more synchronously than in the ideal gait, and <*Δφ*>_CL_ = 0.50 ± 0.02 cycle (Fig. 8K).

The clusters most often used on Boulder edges and tops, C3 (Fig. 8L) and C4 (Fig. 8M), respectively, are approximately asymmetrical metachronal waves with mean phase differences similar in value, but on opposite sides: for C3, <*Δφ*_i_>_R_ = −0.42 ± 0.07 and <*Δφ*_i_>_L_ = 0.38 ± 0.21 cycle, while for C4, <*Δφ*_i_>_R_ = 0.32 ± 0.09 and <*Δφ*_i_>_L_ = −0.41 ± 0.07 cycle. Cluster C3 also has legs L2 and L3 moving in near synchrony. In addition, in clusters C3 and C4, the contralateral leg pairs moved approximately out-of-phase, but more variability than clusters C1 and C2 (<*Δφ*>_CL_ = 0.43 ± 0.25 cycle for both C3 and C4). While this asymmetry in leg motions suggests that the spiders may favor clusters C3 or C4 when encountering features on different sides of the body, the data were insufficient to test this hypothesis.

For comparison, we reanalyzed the data from an earlier study for tarantulas running on smooth, flat, level surfaces (Kane et al., 2025) and found that the gait clusters used by those spiders also corresponded to metachronal wave gaits with varying levels of similarity to the alternating tetrapod: one cluster with <*Δφ*_i_>_R_ = −0.46 ± 0.06, <*Δφ*_i_>_L_ = −0.49 ± 0.06, and <*Δφ*>_CL_ = 0.50 ± 0.03 cycle, similar to cluster C1; a second with <*Δφ*_i_>_R_ = <*Δφ*_i_>_R_ = −0.39 ± 0.08 and <*Δφ*>_CL_ = 0.50 ± 0.01 cycle, similar to cluster C2; and a third, infrequently used cluster with <*Δφ*_i_>_R_ = 0.47 ± 0.04, <*Δφ*_i_>_L_ = −0.35 ± 0.06 cycle, similar to clusters C3 and C4, although with different, near synchronous contralateral coordination (<*Δφ*>_CL_ = 0.09 ± 0.19 cycle).

The gait clusters also differed in the variability of their leg oscillations (Fig. 8C). The lowest values of circular standard deviation, c.s.d., were found for clusters C1 and C2, indicating that the most consistent gaits were used for locomotion on Flat and Hills 1 substrates. The least consistent gait cluster C4 (greatest c.s.d.) was used primarily on the Boulder zones. Mean speeds (Fig. 8D) also differed significantly between clusters in all cases, although the only comparison with a medium effect size was the greater speed for the fastest, C3 compared to the slowest, C4, clusters (Table S3).

Although we were unable to track the heights of tarsi, we observed instances on each substrate in which spiders ran with their forelegs held forward and elevated during the swing phase (Fig. 9A,B, Movie 1), consistent with the spiders using their forelegs for tactile sensing during running. We did not observe the spiders tucking their legs close to their bodies so as to reduce their legspan and avoid contacting boulders or boundaries. Instead, in 90.6% (203/224) of close encounters, spiders running on the Boulders substrate circumnavigated around or on top of the hemisphere while keeping one or more legs (usually forelegs or midlegs) in contact with the boulder, consistent with tactile sensing (Fig. 9C,D). Similar leg motions were observed during wall-following along the boundaries. This pattern of intimate and continued contact between the spider’s legs and boulders or walls often occurred multiple times within a single trial. (Fig. 2D inset, Movie 1)

**Figure 9.**
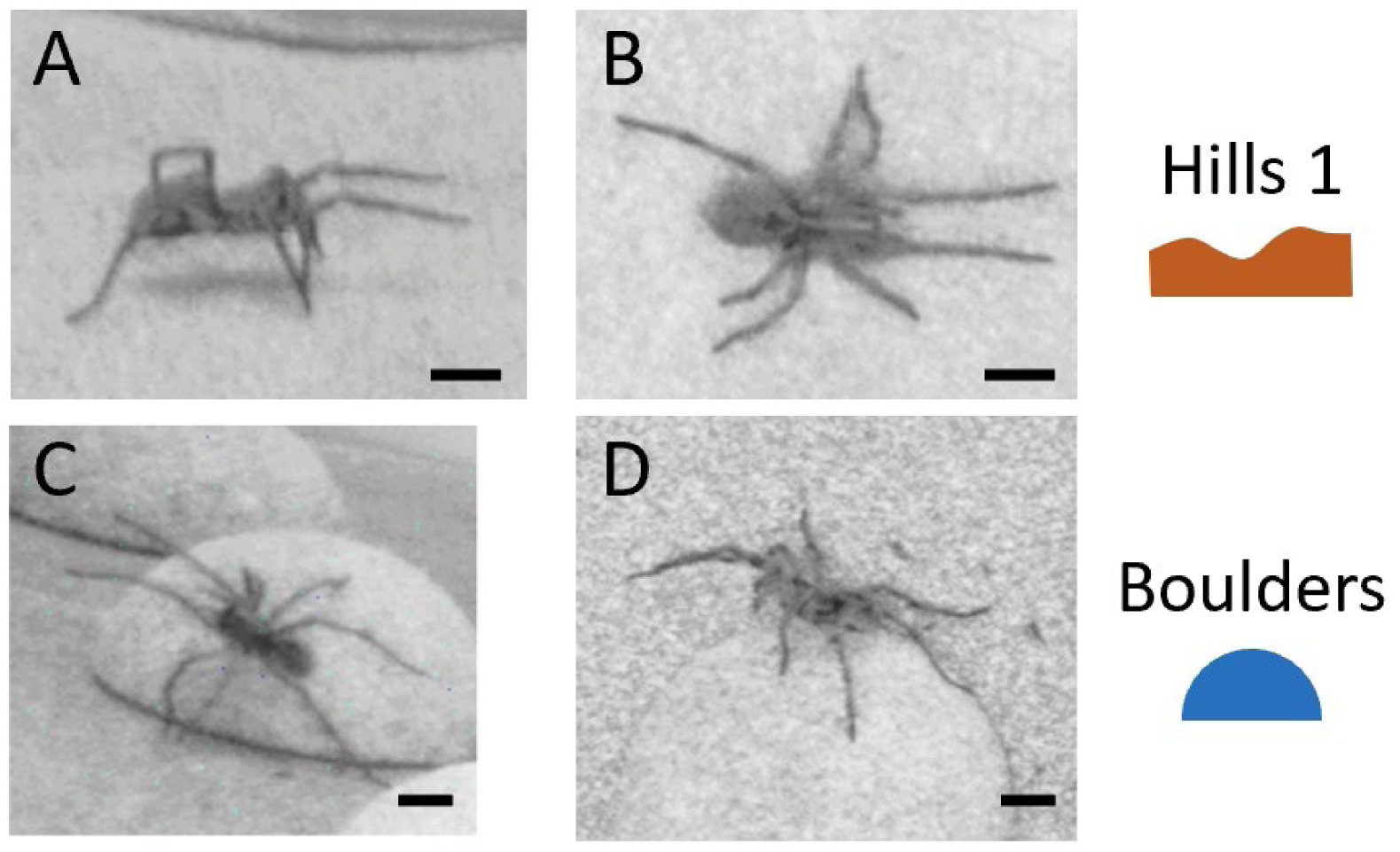
Postures observed during wolf spider locomotion. A) Top and B) side view of posture with forelegs raised used while running on the Hills 1 substrate. E) Top and F) side view of a spider running in the Boulders substrate edge zone with both forelegs raised and the remaining legs on one side in contact with the boulder. (scalebars = 1 cm)

## Discussion

We found that wolf spiders ran on the large-scale complex terrains studied here with undiminished locomotor performance, contrary to results from prior studies of arthropods running on rugged surfaces and obstacle arrays with features less than or similar to body size. Specifically, the spiders ran at similar speeds on a flat surface, hills and artificial boulder lattice, apart from running somewhat faster across the boulder tops and with more variable speeds on the boulder edges and tops. Furthermore, no significant differences were found for stride frequency and stride length among these substrates.

The wolf spiders accomplished this feat using several metachronal wave gaits with varying levels of symmetry, synchronicity and coordination. Interestingly, additional analysis of data from an earlier study revealed that these gaits were similar to those found for tarantulas running on a smooth level surface (Kane et al., 2025). The wolf spiders ran on flat ground primarily using a gait similar to the alternating tetrapod expected for eight-legged arachnids. By contrast, they used more variable gaits to run on the hills and boulder lattice. When running on hills, the spiders most frequently moved legs on their left and right sides in symmetrical metachronal waves that were both more synchronous and more variable than the alternating tetrapod, resulting in a greater number of legs in stance. When running on the edges and tops of the boulders, they used even more variable gaits corresponding to metachronal waves with different coordination patterns on each side of the body.

Interestingly, an earlier study of arachnid locomotion (Weihmann et al., 2015) simulated octopod leg motions and the resulting ground reaction forces for a 0.55 duty factor similar to that measured here. The results of this model indicated that fluctuations in ground reaction forces were at a minimum for metachronal waves with ipsilateral phase differences of ±0.37 cycle, similar to values found in three of the gait clusters in this study; this study also found similar gaits during fast running by trombidid mites. This suggests that the wolf spiders may accommodate for the uncertain footing on hills and boulders by adopting a gait in which they keep more tarsi on the ground and apply more uniform forces across tarsi.

These findings are consistent with most prior studies, which have found primarily that multilegged gaits became more variable as terrain complexity increased (Weihmann, 2020). For example, crabs used increasingly irregular gaits as the roughness of granular terrain increased from *κ* = 0.2 −1.3, *χ* < 0.5 (Li et al., 2013). Ants moving on stepped terrain with *κ* = 1, 0.4 ≤ *χ* ≤ 2.8 used more variable leg motions that transitioned from the alternating tripod to a tetrapod gait as roughness increased from *κ* = 0-1, *χ* = 0.22 (Zeng et al., 2026). Ants also have been found to shift from a tripod to metachronal gait when walking on inclined granular substrates with features much smaller than body size (*κ*, *χ* ≅ 0.1; (Humeau et al., 2019). By contrast, cockroaches did not change their gait or duty factors when running on randomly stepped surfaces with *κ* ≤ 3, *χ* = 0.5 (Sponberg and Full, 2008), and dogs use similar gaits with similar levels of variability to gallop on natural flat and uneven terrains (*κ*, *χ* ≅ 0.11) (Wilshin et al., 2021).

We next consider whether the wolf spiders ran on these complex terrains using paths with increased tortuosity to minimize elevation changes and to avoid obstacles. On hills, these spiders followed paths with tortuosity and local curvature similar to those on the flat substrate, with a weak preference for higher elevations and no preference for running uphill, downhill, or on the level. These results indicate that the wolf spiders did not move on hills so as to minimize changes in gravitational potential energy. The only difference found for wolf spiders running on hills compared to the flat substrate was their more variable gaits.

When moving across the boulders lattice, spiders did follow more tortuous paths than on the flat surface, and they spent less time on boulder tops than predicted for moving randomly over the surface. However, these findings did not correspond to avoiding obstacles altogether: spiders were equally likely to veer toward or away from boulders, they had only a small effect size preference for lower elevations, and they still ran across the tops of boulders in 7.4% of trials.

Instead, the enhanced tortuosity of paths on the boulders lattice resulted from the spiders spending more time very close to and in direct contact with boulders than predicted by chance. Therefore, even though the spiders could elect to cross the lattice in a straight path without contacting any boulders, they instead followed gradually undulating paths that in most cases came within touching distance or closer of each successive boulder. In summary, they ran across the boulders lattice at speeds similar to, or greater than, those used on flat and hills substrates, while following paths consistent with compromising between optimizing distance traveled in a given time, minimizing changes in elevation, and taking advantage of the shelter afforded by boulder edges while fleeing in response to an adverse stimulus.

These findings add to the emerging picture of how various arthropods move and choose paths on complex terrain. The landscapes studied here presented the spiders with different challenges than those posed either by terrains with smaller-scale roughness or by arrays of insurmountable obstacles. The different results found for arthropods moving on complex terrains with features of different sizes is unsurprising given that multiple factors likely influence the extent to which metabolic energy costs determine locomotor behaviors. For example, animals might elect to trade-off the energy cost for moving on inclines in favor of reduced travel time when selecting routes (Holt and Askew, 2012), especially when fleeing a potential predator. They also can use different speeds, postures, and gaits to compensate for challenges when moving uphill or downhill (Birn-Jeffery and Higham, 2014). As a consequence, even whether arthropods move slower, faster or at the same speed on a positively or negatively-inclined slope compared to flat ground depends on specifics of the species and angles considered (Gerald and Thiesen, 2014; Seidl and Wehner, 2008). Specifically, for spiders the data for the effect of incline on speed is consistent with a threshold slope ≥ 30 deg above which changes in elevation influence behavior (Gerald et al., 2017; Hao et al., 2019; Prenter et al., 2012; Silva-Pereyra et al., 2019). This agrees with the present study’s finding of no reduction in speed on the hills (slope ≤ 28 deg). In future work, it would be interesting to study whether spider route choices reflect a preference for lower elevations on terrain with greater slopes and feature heights.

Prior studies of arthropods locomoting on rugged stepped surfaces also found that they often compensated for uncertain footing by passively gliding or dragging their legs (Clifton et al., 2020a; Diaz et al., 2023; Sponberg and Full, 2008). Centipedes traversing lattices of pillars also use passive leg motions and fold their legs compactly to facilitate passage between obstacles (Pierce et al., 2026). Here we observed that wolf spiders passing near boulders frequently extended multiple legs to touch the boulders, rather than folding them to avoid contact, and the corresponding gait analysis was consistent with an increased rate of passive motions for the forelegs and midlegs. While passively moving legs do not provide propulsion, they might serve to stabilize the spider’s body as it circumnavigates a boulder, similar to how a person walking along a wall might lean against a hand for support (Spagna et al., 2011; Weihmann et al., 2015).

We next consider evidence for how the wolf spiders used their senses during running to detect landscape features. Their consistent pattern of touching boulders with multiple legs during close encounters is suggestive of using these legs for tactile sensing. A potential role for tactile sensing is also suggested by observations that the wolf spiders sometimes ran across the flat substrate and hills with their forelegs raised, similar to how cellar spiders (Schmid, 1997) and stick insects (Dürr, 2001) raise their forelegs into an antenna-like posture.

Although we only observed a single instance in which a wolf spider ran into an artificial boulder head-on without first decelerating, there were several instances of this behavior for running into a wall or mirror on all substrates (Movie 1). While this may indicate the spiders do not always see these boundaries, as found for ants failing to visually detect step obstacles during walking (Clifton et al., 2020b), it is also consistent with the known tendency of other small animals to collide with walls, bumps, and other obstacles while running, falling, jumping or flying (Burnett and Combes, 2023; Gart and Li, 2018; Jayaram et al., 2018; Kane et al., 2021; Li et al., 2023; Siddall et al., 2021). Even high-speed collisions with solid objects are unlikely to harm small animals (Haldane, 1985), allowing them to use collisions as a tactic to facilitate rapid locomotor transitions required to change direction, stop moving, or land stably. In future work, it would be interesting to explore quantitatively how often and in which contexts spiders deploy this strategy.

In conclusion, to our knowledge this work is the first study of spider locomotion on solid terrain with complex surface topography. The surfaces studied here had large-scale features similar to hills and boulder fields, corresponding to an understudied regime relevant for both ecology and robotics. To characterize these surfaces, we extended the roughness ratio, *κ*, introduced by (Clifton et al., 2023) to define a corrugation ratio, *χ*, to compare both horizontal and vertical terrain features. Wolf spiders were found to display a robust response to the challenge of running on both hills and boulder fields. Using unsupervised learning-based gait clustering combined with new methods for interpreting the resulting gaits, we also identified specifics of how the spiders adapted their gaits to these terrains. In particular, this approach revealed their use of a wider variety of more variable gaits on the more complex terrains. This work also is novel in its combination of biomechanical analysis of locomotion kinematics and gaits with path geometry in relation to surface topography. Our findings showed that the wolf spiders followed paths on the hills with no increase in tortuosity and no preference for minimizing elevation changes. While they favored lower elevation, more tortuous paths on the boulder fields, the spiders also ran so as to hug the edges of the boulders in most cases while apparently using their feet for guidance and support. Taken together, these findings add to the literature on how animals are able to agilely and flexibly adapt their locomotion to complex terrains, while providing new specifics of the leg motions and trajectories used.

## Acknowledgements

We thank Kent Watson and Ted Brzinski for help with fabricating the arena and substrates, and Tyson Hedrick, Brandon Jackson, and Grace Mackenzie-Smith for helpful discussions about using deep learning networks for pose estimation.

## Data and resource availability

Data and code required to reproduce the results and figures presented here are provided in Dataset 1 (https://doi.org/10.6084/m9.figshare.35107912).

