## Supplemental Materials for "Spiders run on large-scale complex terrain with similar speeds but more variable gaits than across flat surfaces"

† Contributed equally

Corresponding author: samador@haverford.edu


**Movie 1. Video compilation of spider locomotion on various substrates.** Typical videos for spider locomotion on the Flat, Hills 1 and Boulders substrates studied, including closeups of leg motions suggestive of tactile sensing, and examples of head-on collisions.

**Table S1. Locomotion trials analyzed per substrate and specimen.** (N = 10 specimens)

| Substrate | analyzed trials | Trials/specimen (mean ± s.d. [range]) | Trial duration [s] (mean ± s.d. [range]) |
| --- | --- | --- | --- |
| Flat | 105 | 10.7 ± 3.4 [6, 17] | 1.16 ± 0.79 [0.31, 4.02] |
| Hills 1 | 118 | 12 ± 1.4 [10, 15] | 0.84 ± 0.62 [0.14, 3.68] |
| Hills 2 | 111 | 11.1 ± 1.5 [10, 14] | 0.71 ± 0.36 [0.26, 2.26] |
| Boulders | 126 | 12.5 ± 3.4 [9, 18] | 1.12 ± 0.79 [0.22, 3.94] |

**Table S2. Cohen’s d effect size values for kinematics, local curvature and gait metrics.** Effect sizes are positive (negative) if the row is greater than (less than) than the column. Entries are colored according to effect size categories based on (Cohen, 1992) as follows: very small effect size: $d \leq 0.20$ (white); small effect size: $0.20 < d \leq 0.5$ (light gray); medium effect size: $0.50 < d \leq 0.8$ (medium gray); large effect size: $0.8 < d$ (dark gray); very large effect size: $d > 1.2$ (dark gray and boldface).

| **Mean speed (BL/s) by substrate** n = 10 trials/substrate; 1 trial/specimen | | | | | | |
|---|---|---|---|---|---|---|
| | Flat | Hills 1 | Hills 2 | Boulders flat | Boulders edge | Boulders top |
| Flat | *NA* | 0.09 | -0.01 | 0.29 | 0.45 | -0.35 |
| Hills 1 | *NA* | *NA* | -0.13 | 0.22 | 0.38 | -0.45 |
| Hills 2 | *NA* | *NA* | *NA* | 0.37 | 0.55 | -0.39 |
| Boulders flat | *NA* | *NA* | *NA* | *NA* | 0.16 | -0.60 |
| Boulders edge | *NA* | *NA* | *NA* | *NA* | *NA* | -0.72 |
| Boulders top | *NA* | *NA* | *NA* | *NA* | *NA* | |

| **Speed s.d. by substrate** n = 10 trials/substrate; 1 trial/specimen | | | | | | |
|---|---|---|---|---|---|---|
| | Flat | Hills 1 | Hills 2 | Boulders flat | Boulders edge | Boulders top |
| Flat | *NA* | -0.30 | -0.52 | -0.27 | -0.96 | **-2.40** |
| Hills 1 | *NA* | *NA* | -0.23 | -0.03 | -0.78 | **-2.33** |
| Hills 2 | *NA* | *NA* | *NA* | 0.16 | -0.62 | **-2.17** |
| Boulders flat | *NA* | *NA* | *NA* | *NA* | -0.70 | **-2.16** |
| Boulders edge | *NA* | *NA* | *NA* | *NA* | *NA* | **-1.45** |
| Boulders top | *NA* | *NA* | *NA* | *NA* | *NA* | |

| **Local curvature** | | | | | | | |
|---|---|---|---|---|---|---|---|
| | n | Flat | Hills 1 | Hills 2 | Boulders flat | Boulders edge | Boulders top |
| Flat | *15062* | *NA* | 0.03 | -0.001 | -0.32 | -0.40 | **-1.42** |
| Hills 1 | 15775 | *NA* | *NA* | -0.03 | -0.32 | -0.40 | **-1.34** |
| Hills 2 | 14908 | *NA* | *NA* | *NA* | -0.35 | -0.42 | **-1.62** |

| | | | | | | | |
|---|---|---|---|---|---|---|---|
| Boulders flat | 6630 | *NA* | *NA* | *NA* | *NA* | -0.14 | -0.69 |
| Boulders edge | 9190 | *NA* | *NA* | *NA* | *NA* | *NA* | -0.38 |
| Boulders top | 1359 | *NA* | *NA* | *NA* | *NA* | *NA* | |

| **Mean speed by cluster** (C1 n = 11270, C2 n = 14370, C3 n = 4356, C4 n = 5656) | | | |
|---|---|---|---|
| Cluster | C2 | C3 | C4 |
| C1 | 0.15 | -0.25 | 0.48 |
| C2 | | -0.38 | 0.30 |
| C3 | | | 0.69 |

**Table S3. Statistics for ANOVA with Tukey's Honest Significant Difference tests for various kinematics and path measures by substrate.** (1 trial/specimen; n = 10 trials/substrate)

| | Group A | Group B | Lower Limit | A-B | Upper Limit | p-value |
| --- | --- | --- | --- | --- | --- | --- |
| Dependence of intercept of straightness index, SI, vs pathlength data | Flat | Hills 1 | -0.028 | -0.005 | 0.018 | 0.944 |
| | Flat | Hills 2 | -0.025 | -0.001 | 0.022 | 0.999 |
| | Hills 1 | Hills 2 | -0.019 | 0.004 | 0.027 | 0.976 |
| | Flat | Boulders | 0.025 | 0.049 | 0.072 | 6.73E-07 |
| | Hills 1 | Boulders | 0.031 | 0.054 | 0.076 | 1.21E-08 |
| | Hills 2 | Boulders | 0.027 | 0.050 | 0.073 | 2.32E-07 |
| Stride frequency | Flat | Hills 1 | -2.30 | 0.236 | 2.77 | 0.97 |
| | Flat | Boulders | -1.66 | 0.872 | 3.41 | 0.67 |
| | Hills 1 | Boulders | -1.90 | 0.637 | 3.17 | 0.81 |
| Stride length | Flat | Hills 1 | -0.306 | 0.152 | 0.610 | 0.69 |
| | Flat | Boulders | -0.164 | 0.293 | 0.751 | 0.27 |
| | Hills 1 | Boulders | -0.317 | 0.141 | 0.599 | 0.73 |

| | | | | | | |
|---|---|---|---|---|---|---|
| Duty factor Leg L1 | Flat | Hills 1 | 0.0488 | -0.00646 | 0.0359 | 0.92 |
| | Flat | Boulders | -0.0853 | -0.0429 | -0.000539 | 0.047 |
| | Hills 1 | Boulders | -0.788 | -0.0364 | 0.00592 | 0.102 |
| Duty factor Leg L2 | Flat | Hills 1 | -0.536 | -0.0157 | 0.0222 | 0.57 |
| | Flat | Boulders | -0.0454 | -0.00754 | 0.0304 | 0.88 |
| | Hills 1 | Boulders | -0.298 | 0.00814 | 0.0460 | 0.86 |
| Duty factor Leg L3 | Flat | Hills 1 | -0.0530 | -0.0144 | 0.0241 | 0.63 |
| | Flat | Boulders | -0.0485 | -0.00998 | 0.0285 | 0.80 |
| | Hills 1 | Boulders | -0.0340 | 0.00446 | 0.0430 | 0.96 |
| Duty factor Leg L4 | Flat | Hills 1 | -0.0658 | -0.0172 | 0.0313 | 0.66 |
| | Flat | Boulders | -0.0971 | -0.0485 | 0.0000518 | 0.0502 |
| | Hills 1 | Boulders | -0.0798 | -0.0313 | 0.0173 | 0.26 |
| Duty factor Leg R4 | Flat | Hills 1 | -0.0920 | -0.0363 | 0.0193 | 0.26 |
| | Flat | Boulders | -0.102 | -0.0465 | 0.00915 | 0.11 |
| | Hills 1 | Boulders | -0.0659 | -0.0102 | 0.0455 | 0.89 |

| | | | | | | |
|---|---|---|---|---|---|---|
| Duty factor Leg R3 | Flat | Hills 1 | -0.0527 | -0.0129 | 0.0269 | 0.70 |
| | Flat | Boulders | -0.0464 | -0.00656 | 0.0332 | 0.91 |
| | Hills 1 | Boulders | -0.0335 | 0.00633 | 0.0461 | 0.92 |
| Duty factor Leg R2 | Flat | Hills 1 | -0.0562 | -0.0131 | 0.0301 | 0.74 |
| | Flat | Boulders | -0.0584 | -0.0152 | 0.0279 | 0.66 |
| | Hills 1 | Boulders | -0.0453 | -0.00217 | 0.0410 | 0.99 |
| Duty factor Leg R1 | Flat | Hills 1 | -0.0317 | 0.000332 | 0.0324 | 1.00 |
| | Flat | Boulders | -0.659 | -0.0339 | -0.00178 | 0.037 |
| | Hills 1 | Boulders | -0.0663 | -0.0342 | -0.00211 | 0.035 |

**Table S4. Residuals for chi-squared tests of the number of legs in stance, number of legs moving less than tracking error, and distribution of clusters among substrates.**

**Number of Legs in stance** (1 trial/specimen; n = 10 trials/substrate)

| Substrate/Number of legs | 0 | 1 | 2 | 3 | 4 | 5 | 6 | 7 | 8 |
| --- | --- | --- | --- | --- | --- | --- | --- | --- | --- |
| Flat | -3.32 | -2.20 | 2.28 | 6.01 | 9.00 | -5.13 | -11.19 | -7.23 | -5.26 |
| Hills 1 | -0.89 | -1.78 | 0.19 | -1.38 | -0.39 | -1.40 | 3.54 | 1.05 | 6.31 |
| Boulders | 3.22 | 3.14 | -1.86 | -3.32 | -6.37 | 5.00 | 5.35 | 4.50 | -1.40 |

**Number of legs moving less than tracking error** (1 trial/specimen; n = 10 trials/substrate)

| Substrate/Leg | L1 | L2 | L3 | L4 | R4 | R3 | R2 | R1 |
| --- | --- | --- | --- | --- | --- | --- | --- | --- |
| Flat | 0.45 | -0.8 | -1.78 | 3.23 | 2.65 | -3.27 | -1.19 | 0.08 |
| Hills 1 | 0.74 | 2.24 | -0.26 | -1.19 | 2.57 | -2.11 | -0.29 | -1.85 |
| Boulders | -0.43 | -0.11 | 1.05 | -1.5 | -2.11 | 2.34 | 0.73 | 0.41 |

**Distribution of clusters among substrate zones**

| Substrate/Cluster | n | C1 | C2 | C3 | C4 |
| --- | --- | --- | --- | --- | --- |
| Flat | 8980 | 27.18 | -8.97 | 10.47 | -33.27 |
| Hills 1 | 11531 | -15.37 | 26.92 | -12.28 | -10.44 |
| Boulder flat | 5895 | 4.81 | -6.50 | -1.72 | 5.09 |
| Boulder edge | 8736 | -12.27 | -14.71 | -1.76 | 42.31 |
| Boulder top | 510 | -6.55 | -7.36 | 27.58 | -3.21 |

**Table S5. Result of t-tests and Cohen’s d effect sizes for Duty Factor analyzed by legs and substrates.** Entries are colored according to effect size categories based on (Cohen, 1992) as follows: very small effect size: $d \leq 0.20$ (white); small effect size: $0.20 < d \leq 0.5$ (light gray); medium effect size: $0.50 < d \leq 0.8$ (medium gray); large effect size: $0.8 < d$ (dark gray); very large effect size: $d > 1.2$ (dark gray and boldface). (1 trial/specimen; $n = 10$ trials/substrate)

| | A | B | p-value | Effect size |
|---|---|---|---|---|
| Flat | Forelegs | Middle legs | 1.59e-08 | **-1.68** |
| | Hindlegs | Middle legs | 5.39e-09 | **-2.18** |
| | Forelegs | Hindlegs | 0.026 | 0.74 |
| Hills 1 | Forelegs | Middle legs | 3.96e-07 | **-1.64** |
| | Hindlegs | Middle legs | 5.00e-05 | **-1.42** |
| | Forelegs | Hindlegs | 0.94 | -0.03 |
| Boulders | Forelegs | Middle legs | 0.032 | -0.63 |
| | Hindlegs | Middle legs | 0.0084 | -0.88 |
| | Forelegs | Hindlegs | 0.34 | 0.30 |

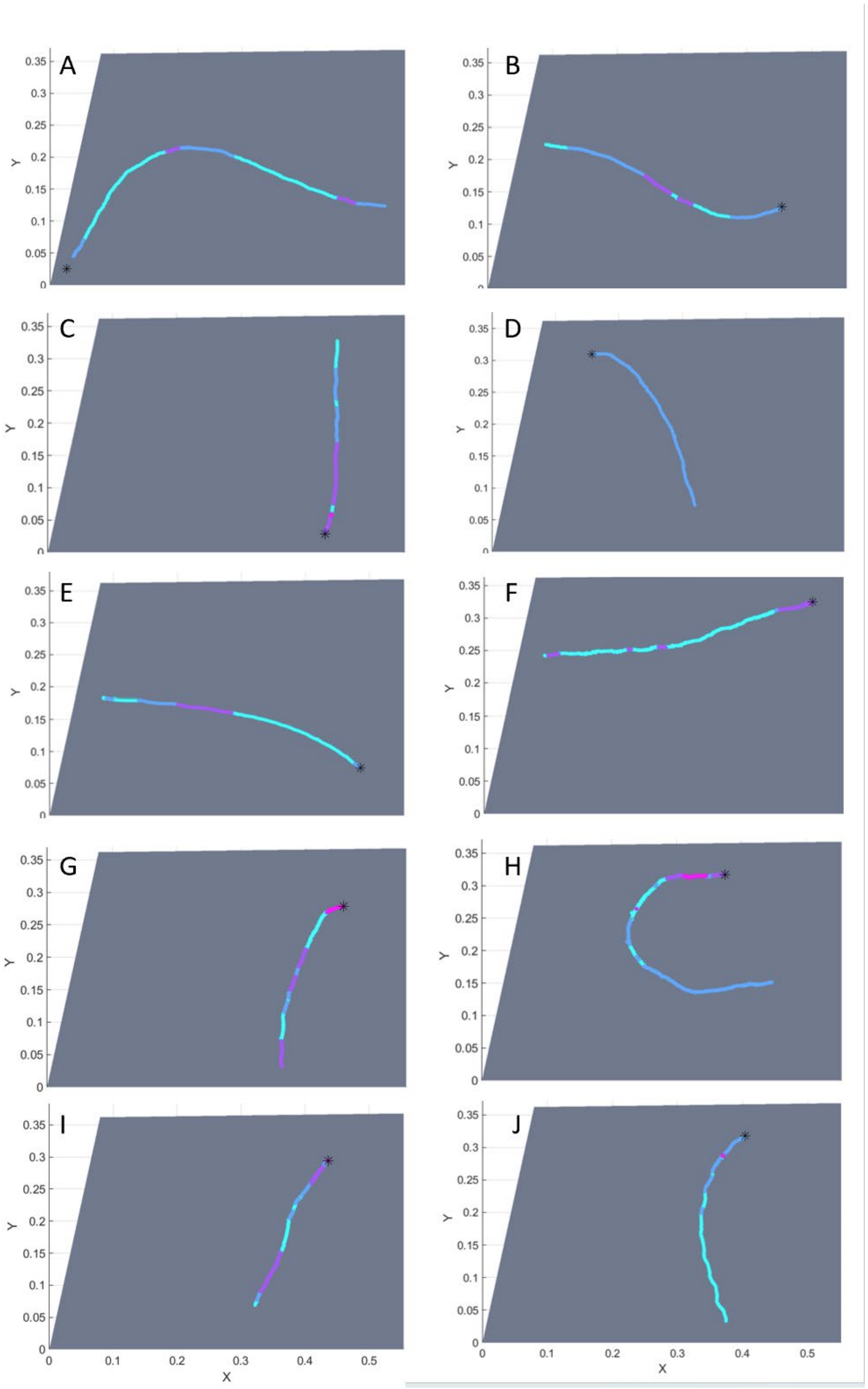


**Figure S1. All paths on the Flat substrate analyzed for gait analysis colored by the gait cluster assigned at each point.** See key for cluster colors in Fig. 8; x,y are in m. Specimens are in the same order in Fig. S1-3.

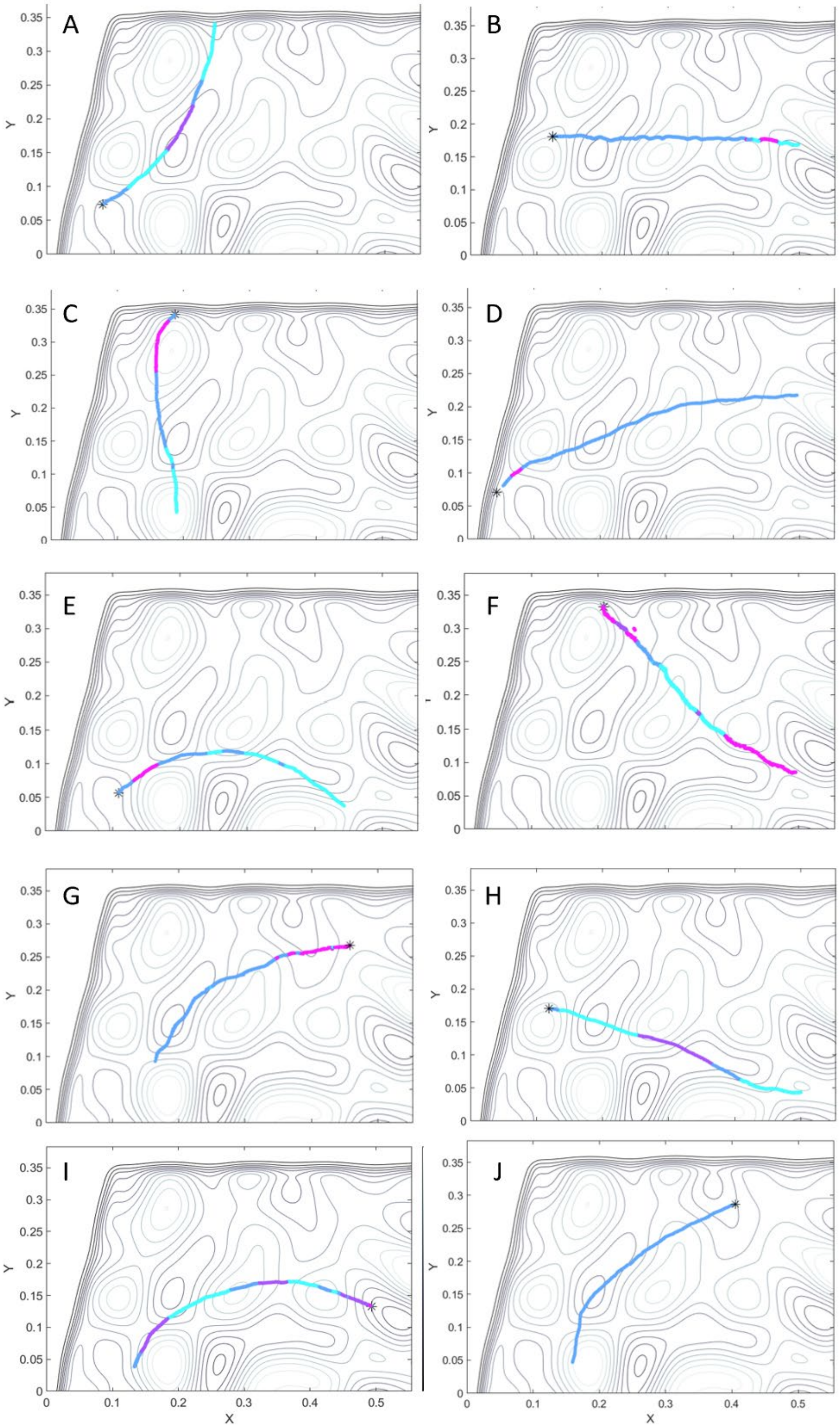


**Figure S2. All paths on the Hills 1 substrate analyzed for gait analysis colored by the gait cluster assigned at each point.** See key for cluster colors in Fig. 8; x,y are in m. Specimens are in the same order in Fig. S1-3.

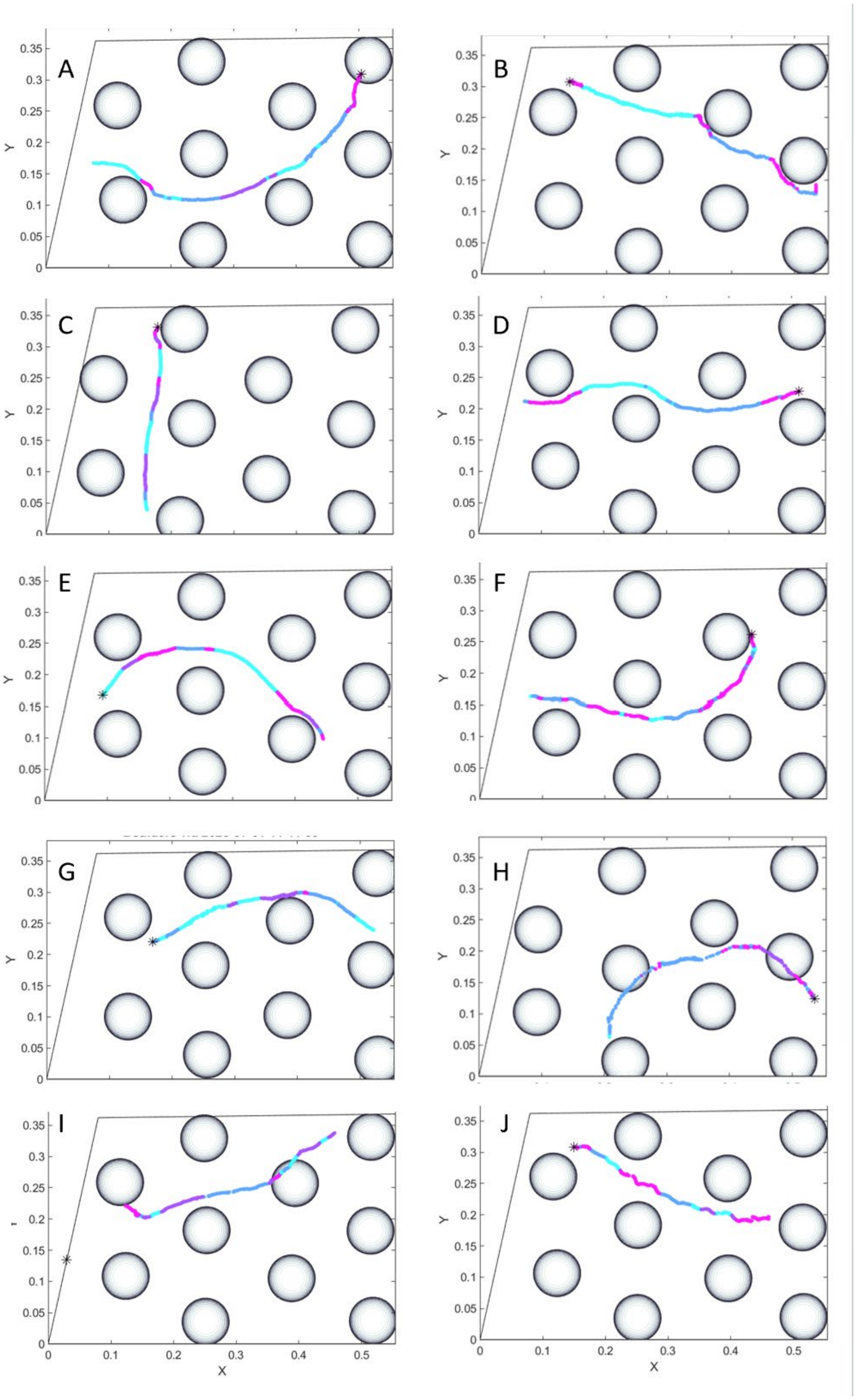


**Figure S3. All paths on the Boulders substrate analyzed for gait analysis colored by the gait cluster assigned at each point.** See key for cluster colors in Fig. 8; x,y are in m. Specimens are in the same order in Fig. S1-3.
